# Paired lipid profiles and clinical trajectories in non-small cell lung cancer: primary tumours and mediastinal lymph nodes

**DOI:** 10.64898/2026.12.18.775341

**Authors:** Javad Alizadeh, Kianoosh Naghibzadeh, Mahdi Akhavan, Amir Barzegar Behrooz, Simone C. da Silva Rosa, Sajjad Aftabi, Bhavya Bhushan, Fariba Fayazbakhsh, Mohsen Mohammad, Farhad Kohan, Rui Vitorino, Michael R. Mowat, Naseer Ahmed, Amir Ravandi, Biniam Kidane, Saeid Ghavami

## Abstract

**Background:** Lipid metabolism supports membrane remodelling and mitochondrial fuel use in lung cancer. We asked which primary-to-node lipid shifts recur within patients and which pathways their predicted targets share.

**Methods:** Targeted mass spectrometry measured 306 lipids in 25 classes in paired specimens from five patients with non-small cell lung cancer. Three sampled nodes contained tumour and two were histologically negative. One non-malignant pair provided disease context. We integrated paired shifts, specimen pathology, clinical histories and predicted-target pathway annotation.

**Results:** Thirty five species shifted concordantly across the three tumour-positive pairs and 236 across the two tumour-negative pairs. Selected long-chain acylcarnitines increased in tumour-positive nodes. In both negative pairs, 39 triacylglycerols and 13 diacylglycerols were higher in nodes and 20 cholesteryl esters were higher in primary tumours. No species met the adjusted 5% threshold. Neuroactive ligand–receptor interaction and phospholipase D signalling ranked among the five leading annotations in both groups. Patient-level balanced accuracy was 0.83 (exact P = 0.30).

**Conclusions:** Lung-to-node lipid differences extended to histologically negative nodes. These findings prioritise phospholipid turnover and mitochondrial fatty-acid handling for investigation in defined cell populations.

**Graphical abstract:** 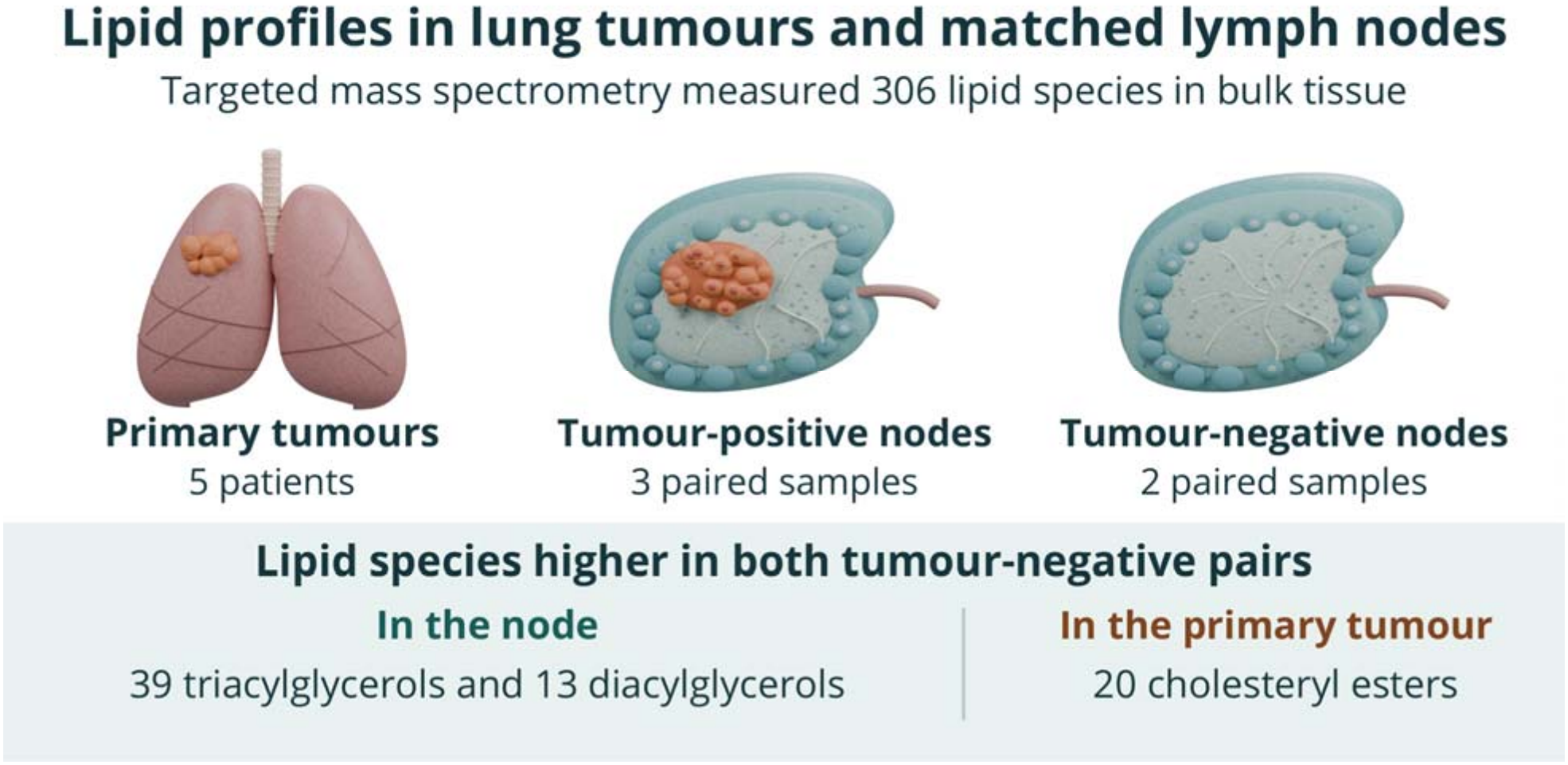

Fat levels varied in three lymph nodes with cancer. In the two nodes where no cancer was seen, several fats that store energy were higher. The paired lung tumours had more fats that store cholesterol.

## Background

Lung cancer accounted for approximately 2.5 million diagnoses and 1.8 million deaths worldwide in 2022^1^. In non-small cell lung cancer (NSCLC), involvement of mediastinal lymph nodes affects staging and treatment planning^2,3^. Yet the clinical nodal category describes the patient, whereas a lipid measurement describes the particular specimen sampled. Spatial studies of matched lung tumours and nodal metastases show malignant cells interspersed with residual lymphoid structures and distinct myeloid and T-cell populations^4^. Single-cell profiling has also identified differences in immunometabolism between involved and uninvolved nodes^5^. Even a histologically negative draining node can have an altered immune phenotype^6^. Immune profiling after neoadjuvant checkpoint blockade has also shown that treatment context matters when interpreting resected tumour-draining nodes^7^. These observations make the pathology of the sampled node central to interpreting its lipid composition.

The lymph-node environment also shapes the substrates available to cancer cells. In mouse models, YAP-dependent fatty-acid oxidation supported nodal colonisation^8^. Human NSCLC tissues show changes in acylcarnitines and ceramides^9^, and paired tumour and surrounding lung tissue differ in glycerophospholipids, sphingolipids and cholesteryl esters^10^. The direction of a tissue-level change can differ from the response of a constituent cell. In human lung adenocarcinoma, free cholesterol and cholesteryl esters accumulated in tumour tissue, while macrophages isolated from tumours contained less cholesterol than alveolar macrophages from adjacent lung^11^. Pairing a tumour with its own draining node addresses between-patient variation while retaining this biological difference between compartments.

Several lipid pathways also influence how cells move and survive. Knockdown of ceramide synthase 6 (CERS6) altered ceramide profiles, reduced migration and invasion in lung cancer cells and impaired metastasis in mice^12^. In lung adenocarcinoma models, the phosphatidylcholine-remodelling enzyme lysophosphatidylcholine acyltransferase 1 (LPCAT1) influenced PI3K–AKT–MYC signalling and brain metastasis^13^. These experiments provide biological reasons to examine individual lipid species in paired tissue. They also illustrate why an abundance difference alone cannot identify the enzyme or metastatic process responsible.

Autophagy provides a link between lipid use and cell behaviour. In our studies, inhibiting autophagy attenuated transforming growth factor β1 (TGF-β1)-induced mesenchymal marker expression, migration and contraction in A549 and H1975 NSCLC cells^14^. We therefore developed assays that measure autophagic flux alongside epithelial–mesenchymal transition (EMT) markers and behaviour^15^. Work in A549 cells implicated the autophagy cargo receptor SQSTM1/p62 in the duration of SMAD2 phosphorylation and in EMT^16^. In related NSCLC models, disrupting autophagy reduced TGF-β receptor internalisation and shortened SMAD2/3 signalling^17^. Thus, membrane trafficking offers a specific route through which lipid turnover could influence a response to the tumour microenvironment.

Mitochondrial quality control becomes particularly relevant when a cancer cell loses attachment. We previously described complementary methods for measuring mitochondrial turnover^18^ and comparing lipid profiles in attached and detached NSCLC cells^19^. In A549 cells, depletion of PTEN-induced kinase 1 (PINK1) increased vulnerability to glycolytic inhibition^20^. In lung adenocarcinoma persisters, PINK1-mediated mitophagy sustained respiration during MAPK inhibition^21^. A second link is BCL2-like protein 13 (BCL2L13), which inhibits ceramide synthases CERS2 and CERS6 in glioblastoma models^22,23^. Our lung adenocarcinoma preprint associates BCL2L13 attenuation with impaired mitophagy, increased mesenchymal features, reduced detachment-induced apoptosis (anoikis) and adhesion-dependent sphingolipid remodelling^24^. These experiments motivated examining acylcarnitines and sphingolipids together in human specimens.

Here we asked which lipid changes recur between a primary lung tumour and its matched mediastinal node, and which depend on the individual pair. We hypothesised that some shifts would be detectable even in histologically tumour-negative nodes, while tumour-positive pairs would also show patient-specific changes. We first examined each patient’s lipid-class profile and predicted-target pathways alongside imaging, pathology and treatment history. We then compared species-level shifts within each sampled-node group, examined shared and differently ranked Kyoto Encyclopedia of Genes and Genomes (KEGG) annotations, and assessed whether the results depended on the analytical floor. A non-malignant pulmonary disease pair provided a separate comparison. The five-patient classification analysis was secondary to these biological questions.

## Methods

### Study design, participants and pathology

This exploratory study used specimens from the University of Manitoba protocol “The Potential Application of Mitophagy Signature as a Novel Prognostic Approach in Lung Cancer Metastasis.” Participants were recruited through CancerCare Manitoba and the Thoracic Clinical Program at Health Sciences Centre, Winnipeg, during 2019–2023. All gave written informed consent before enrolment. The University of Manitoba Biomedical Research Ethics Board approved the protocol on 9 October 2018 (HS21943 [B2018:066]). An institutional material transfer agreement governed transfer of coded specimens between participating centres.

Clinical and pathology information was abstracted from CancerCare Manitoba and Health Sciences Centre records. We retained the primary diagnosis, sampled nodal station and histology, recorded patient-level TNM category, smoking history, available molecular and PD-L1 findings, baseline imaging, treatment and follow-up. Group assignment used the pathology of the node submitted for lipidomics. A positive node at a different station did not change that assignment. Treatment histories were descriptive. Response and survival were not modelled.

### Specimen collection and lipid measurement

Primary-site tissue was obtained by clinically indicated bronchoscopy or surgical resection. Mediastinal nodal tissue was sampled under real-time ultrasound guidance by endobronchial ultrasound-guided transbronchial needle aspiration. Published practice guidance describes acquisition and handling of these samples^25^. Coded research specimens for molecular analysis were collected in phosphate-buffered saline and transferred on ice, with a target transfer time of 30–60 minutes. Visible blood was removed before homogenisation. The material analysed was bulk tissue.

We profiled lipids by targeted liquid chromatography–tandem mass spectrometry (LC–MS/MS). Protein concentrations were measured and equalised for submission. Lipids were extracted using chloroform/methanol (2:1, v/v). Following homogenisation, sonication and clarification by centrifugation, internal standards were added before phase separation. Extracts were dried under nitrogen, reconstituted in water-saturated butanol and methanol containing 10 mM ammonium formate, and clarified. A ZORBAX C18 column (Agilent Technologies, Santa Clara, CA, USA) was coupled to a 4000 QTRAP mass spectrometer (AB SCIEX, Concord, ON, Canada) operated in scheduled multiple-reaction monitoring mode. Free fatty acids (FFAs) were measured in negative electrospray mode and the remaining analytes in positive mode. Lipid abundances were normalised to sample protein. We calculated ratios without further sample-level rescaling. Reported species names retain the structural resolution of the assay^26^. Analytical and statistical transformations are specified separately, consistent with lipidomics reporting recommendations^27^.

### Statistical analysis and predicted-target annotation

The patient was the biological unit. For each species we calculated logL(nodal abundance/paired pulmonary abundance). For each lipid class we summed its species within each specimen before calculating the ratio. Class heatmaps were row-standardised within a pair and therefore display direction only. The magnitude of a shift was calculated from the underlying protein-normalised values. Each patient provided one specimen per compartment. No individual pair was tested for statistical significance. The non-malignant disease pair was analysed descriptively and excluded from all NSCLC group analyses.

Within each group defined by sampled-node histology, we used two-sided paired t-tests on logL abundances, with Benjamini–Hochberg correction across all measured species. We used q < 0.05 for adjusted significance. An absolute mean paired logL ratio >1 and nominal P < 0.05 defined the exploratory volcano display. Heatmaps of individual species used row-standardised logL abundances for the 25 smallest paired-test P values. Principal component analysis (PCA) used all species, logL-transformed and scaled to unit variance within each group. A concordant species had the same non-zero shift direction in every patient in that group. Pearson and Spearman coefficients compared paired-shift vectors descriptively.

Lipid selection for pathway annotation was defined for each analysis. Within an individual pair, we selected species with an absolute logL ratio >1. For tumour-positive pairs, exploratory partial least-squares discriminant analysis (PLS-DA, MetaboAnalyst 6.0) used primary versus node tissue labels and autoscaled protein-normalised abundances without log transformation. First-component variable importance in projection (VIP) ≥1.4 defined the input set. A one-component recalculation checked computational agreement. For tumour-negative pairs, selection required concordance, an absolute mean logL ratio >1 and nominal paired P < 0.05. The two input rules do not support statistical comparison of pathway ranks between groups.

For structure-informed annotation, selected lipids were matched to Human Metabolome Database structures represented in SMILES (simplified molecular-input line-entry system) notation, following our lipidomics workflow^19^. Some mass-spectrometric annotations identify only a sum composition or partial acyl-chain composition. More than one isomer can therefore fit the same measured feature^26,28^. SwissTargetPrediction inferred human proteins by two- and three-dimensional similarity to compounds with known activity^29^. We used the full STRING network with a minimum interaction score of 0.700 for protein associations^30^. This score applies to network edges. Target predictions depend on the structure submitted. We ranked KEGG terms for the predicted proteins by enrichment signal^31^. Bubble plots report that signal, the mapped gene count and the enrichment false-discovery rate. For each nodal group we report the five leading terms and adjacent ranks to show their biological context. Enrichment probabilities and multiplicity correction for lipid abundances address different questions.

The exploratory nodal-status model used one row per patient with NSCLC. Its 25 prespecified predictors were paired logL class ratios. We fitted L2-penalised logistic regression with balanced class weights and inverse regularisation C = 0.1. Scaling was fitted in each leave-one-patient-out training fold and applied to the held-out patient, avoiding information leakage^32^. We assessed accuracy, balanced accuracy, receiver operating characteristic area under the curve (AUC) and Brier score at a decision threshold of 0.50 where applicable. All ten assignments of three positive and two negative labels, including the observed assignment, were enumerated and the model refitted. Exact upper-tail P values were the proportion of assignments attaining the observed value or higher. A Euclidean pseudo-F test provided a complementary multivariate assessment.

Sensitivity analyses varied C from 0.01 to 10 and compared class totals, all species and species remaining after numerical-floor exclusion. In the study-wide NSCLC filter, a species was excluded if any of ten specimens had abundance ≤0.000001. We also examined group-specific and within-pair exclusions. Class totals, directional concordance, correlations, paired tests, multiple-testing correction and lipid selection were recalculated as appropriate. Target prediction and pathway enrichment were not rerun after exclusion. Clinical covariates were not fitted in five patients. Supplementary Methods S1 and Supplementary Analysis 1 describe the implementation and provide the processed-data workflow.

### Use of generative AI

The authors used ChatGPT (OpenAI, including GPT-6 Astra Pro) to assist with writing and debugging analysis code, reanalysing previously processed, protein-normalised lipid measurements, checking numerical consistency across the text, tables and figures, and preparing figures. Only coded, de-identified study data were used in this work. The graphical abstract uses computationally rendered anatomical schematics to illustrate the paired tissue comparisons. The lipid counts shown in it come from the analyses reported in the Results.

## Results

### Clinical findings and pathology of the sampled specimens

Five participants had NSCLC and one had Aspergillus-associated pulmonary disease. The age range was 50–67 years across all six. Three NSCLC cases had squamous cell carcinoma (P1, P2 and P6) and two had adenocarcinoma (P4 and P5). All five primary tumours contained carcinoma. Three sampled nodes were tumour-positive (P2, P5 and P6) and two were histologically tumour-negative (P1 and P4). In P1, station 4L was involved clinically, whereas the station 7 specimen used for lipidomics was negative. P3 had no malignancy in either specimen (Table 1).

**Table 1.** Clinical characteristics and pathology of the paired specimens.

| **A. Paired specimens** |  |  |  |  |  |
| **Patient** | **Diagnosis** | **Pulmonary specimen** | **Node profiled and histology** |  |  |
|---|---|---|---|---|---|
| P1 | Squamous NSCLC | Primary tumour, positive | Station 7, negative for malignancy |  |  |
| P2 | Squamous NSCLC | Left lower-lobe primary, positive | Station 4L, squamous carcinoma |  |  |
| P3 | Aspergillus-associated disease | Pulmonary lesion, non-malignant | Station 4R, negative for malignancy |  |  |
| P4 | Adenocarcinoma | Right upper-lobe mass, positive | Station 4R, negative for malignancy |  |  |
| P5 | Adenocarcinoma | Right lower-lobe mass, positive | Station 4R, adenocarcinoma |  |  |
| P6 | Squamous NSCLC | Right lower-lobe primary, positive | Station 7, squamous carcinoma |  |  |
| **B. Patient-level staging and clinical context** |  |  |  |  |  |
| **Patient** | **Sampled-node group** | **Recorded TNM** | **PD-L1** | **Smoking** | **Clinical or molecular context** |
| P1 | Negative | T4N2M0 | 50–60% | Former | Separate station 4L involved. Molecular profile unavailable. |
| P2 | Positive | T3N2M0 | 5–10% | Former | Molecular profile unavailable. |
| P3 | Disease comparator | Not applicable | Not applicable | Former | Non-malignant pulmonary disease. |
| P4 | Negative | T4N0M0 | <1% | Former | ALK-negative. KRAS, STK11 and TP53 variants. |
| P5 | Positive | T3N2M0 | 5% | Current | ALK-negative. KRAS and TP53 variants. |
| P6 | Positive | T2N3M0 | <1% | Current | Molecular profile unavailable. |

TNM is the recorded patient-level category. Staging edition and the clinical or pathological basis were incompletely documented. PD-L1 assay, scoring method and tested tissue were not consistently specified. P1–P6 are study designations.

All five participants with NSCLC had documented tobacco exposure. Recorded PD-L1 values ranged from <1% to 50–60%. The median BMI in the three patients with tumour-positive samples was 30.4 kg/m². Molecular reports were available for the two adenocarcinomas. P4 had KRAS Q61L, truncating STK11 Y261* and two TP53 variants. P5 had KRAS G13D and TP53 S241F (Table 2).

**Table 2.** Molecular findings reported for the two lung adenocarcinomas.

| **Patient** | **Gene** | **Exon or intron** | **cDNA variant** | **Protein change** | **VAF** | **Report classification** |
|---|---|---|---|---|---|---|
| P4 | KRAS | 3 | NM_004985.5:c.182A>T | p.Gln61Leu (Q61L) | 24.0% | Tier IA; pathogenic |
| P4 | STK11 | 6 | NM_000455.5:c.783C>A | p.Tyr261* (Y261*) | 20.0% | Tier 2C; pathogenic |
| P4 | TP53 | Intron 9 (splice donor) | NM_000546.6:c.993+1G>T | Splice-site variant | 16.0% | Tier 2C; pathogenic |
| P4 | TP53 | 8 | NM_000546.6:c.892G>T | p.Glu298* (E298*) | 8.37% | Tier 2C; pathogenic |
| P5 | KRAS | 2 | NM_004985.5:c.38G>A | p.Gly13Asp (G13D) | 73.0% | Tier IA; pathogenic |
| P5 | TP53 | 7 | NM_000546.6:c.722C>T | p.Ser241Phe (S241F) | 49.0% | Tier 2C; likely pathogenic |

VAF, variant allele fraction. Transcript identifiers, protein changes and tier classifications are as reported by the clinical laboratory. Molecular reports were unavailable for the squamous carcinomas.

Baseline imaging, treatment, first progression and subsequent course are given for each participant in Table 3. Four of the five patients with NSCLC received definitive concurrent chemoradiotherapy. P6 received chemotherapy alone because of disease extent. Imaging findings elsewhere in the mediastinum and later sites of progression were recorded separately from the pathology of the sampled node.

**Table 3.**
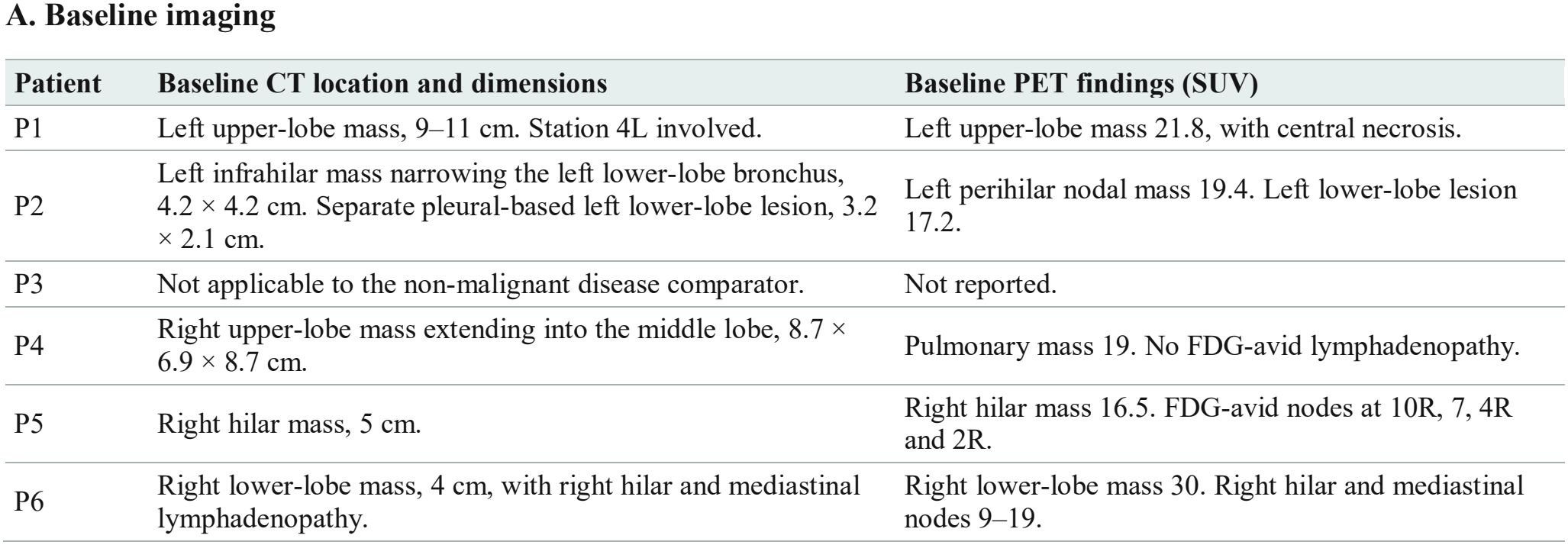
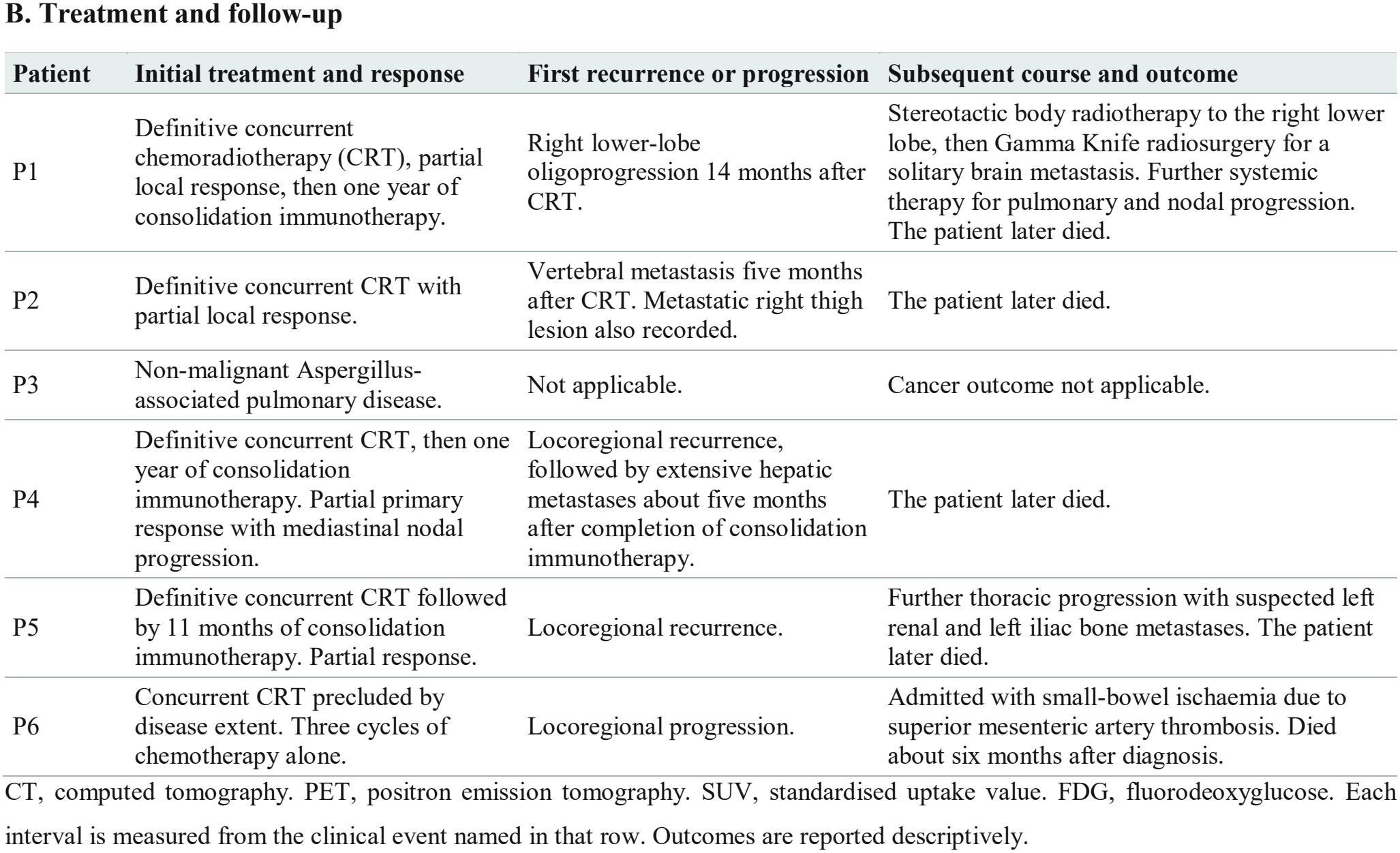
Baseline imaging, treatment and clinical course by patient.

| **A. Baseline imaging** |  |  |  |
| **Patient** | **Baseline CT location and dimensions** | **Baseline PET findings (SUV)** |  |
|---|---|---|---|
| P1 | Left upper-lobe mass, 9–11 cm. Station 4L involved. | Left upper-lobe mass 21.8, with central necrosis. |  |
| P2 | Left infrahilar mass narrowing the left lower-lobe bronchus, 4.2 × 4.2 cm. Separate pleural-based left lower-lobe lesion, 3.2 × 2.1 cm. | Left perihilar nodal mass 19.4. Left lower-lobe lesion 17.2. |  |
| P3 | Not applicable to the non-malignant disease comparator. | Not reported. |  |
| P4 | Right upper-lobe mass extending into the middle lobe, 8.7 × 6.9 × 8.7 cm. | Pulmonary mass 19. No FDG-avid lymphadenopathy. |  |
| P5 | Right hilar mass, 5 cm. | Right hilar mass 16.5. FDG-avid nodes at 10R, 7, 4R and 2R. |  |
| P6 | Right lower-lobe mass, 4 cm, with right hilar and mediastinal lymphadenopathy. | Right lower-lobe mass 30. Right hilar and mediastinal nodes 9–19. |  |
| **B. Treatment and follow-up** |  |  |  |
| **Patient** | **Initial treatment and response** | **First recurrence or progression** | **Subsequent course and outcome** |
| P1 | Definitive concurrent chemoradiotherapy (CRT), partial local response, then one year of consolidation immunotherapy. | Right lower-lobe oligoprogression 14 months after CRT. | Stereotactic body radiotherapy to the right lower lobe, then Gamma Knife radiosurgery for a solitary brain metastasis. Further systemic therapy for pulmonary and nodal progression. The patient later died. |
| P2 | Definitive concurrent CRT with partial local response. | Vertebral metastasis five months after CRT. Metastatic right thigh lesion also recorded. | The patient later died. |
| P3 | Non-malignant Aspergillus-associated pulmonary disease. | Not applicable. | Cancer outcome not applicable. |
| P4 | Definitive concurrent CRT, then one year of consolidation immunotherapy. Partial primary response with mediastinal nodal progression. | Locoregional recurrence, followed by extensive hepatic metastases about five months after completion of consolidation immunotherapy. | The patient later died. |
| P5 | Definitive concurrent CRT followed by 11 months of consolidation immunotherapy. Partial response. | Locoregional recurrence. | Further thoracic progression with suspected left renal and left iliac bone metastases. The patient later died. |
| P6 | Concurrent CRT precluded by disease extent. Three cycles of chemotherapy alone. | Locoregional progression. | Admitted with small-bowel ischaemia due to superior mesenteric artery thrombosis. Died about six months after diagnosis. |

CT, computed tomography. PET, positron emission tomography. SUV, standardised uptake value. FDG, fluorodeoxyglucose. Each interval is measured from the clinical event named in that row. Outcomes are reported descriptively.

### Patient-level lipid profiles in clinical context

Targeted LC–MS/MS yielded positive abundance measurements for 306 lipids in 25 analytical classes, including separate LPC and ether-linked LPC classes, with no missing entries. Figure 1A–F shows within-pair directions for the class totals. Figure 1G–L shows pathways assigned to predicted targets of individual lipids with greater than twofold differences. We read each heatmap alongside the paired specimen pathology and clinical trajectory.

**Figure 1.**
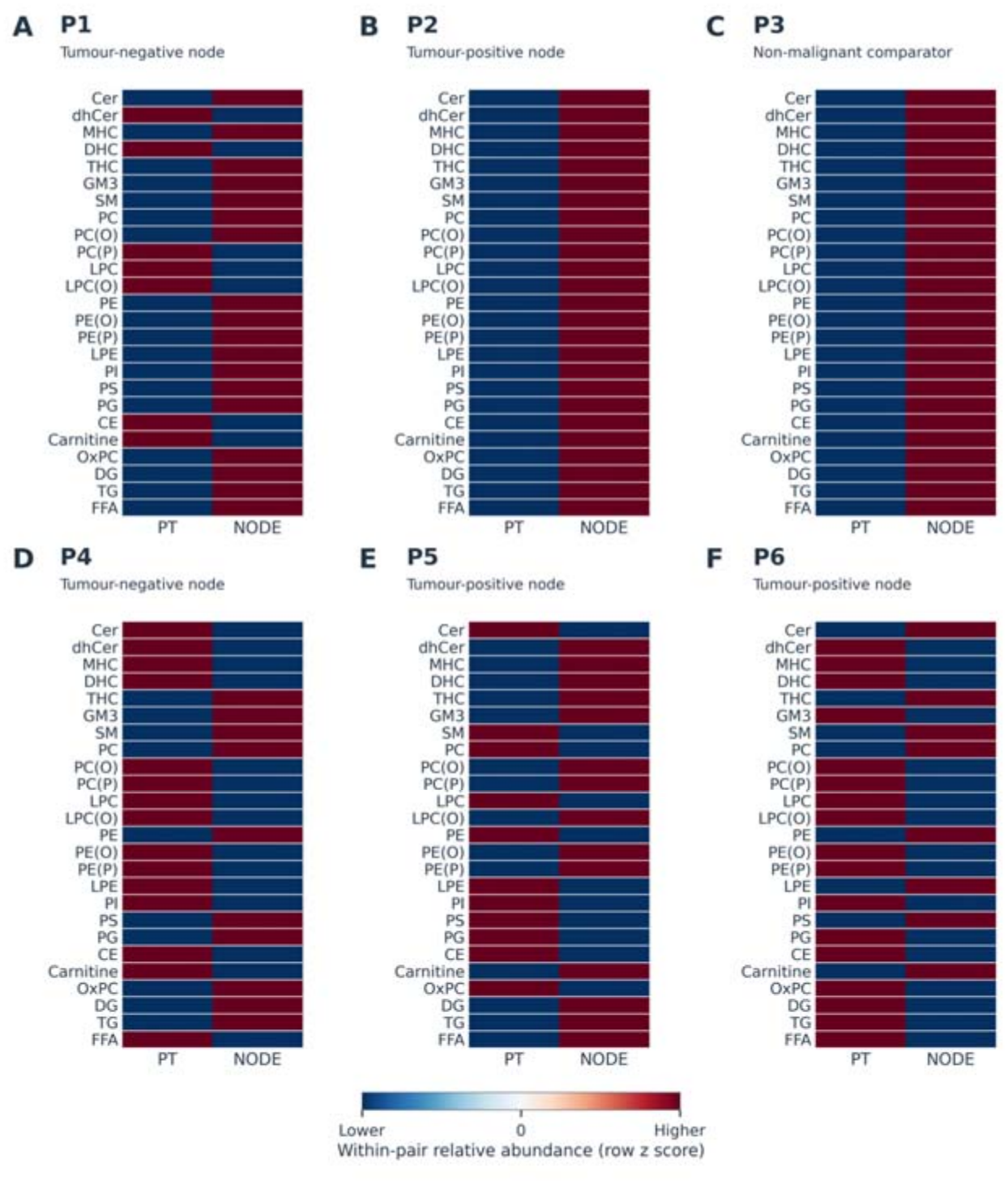
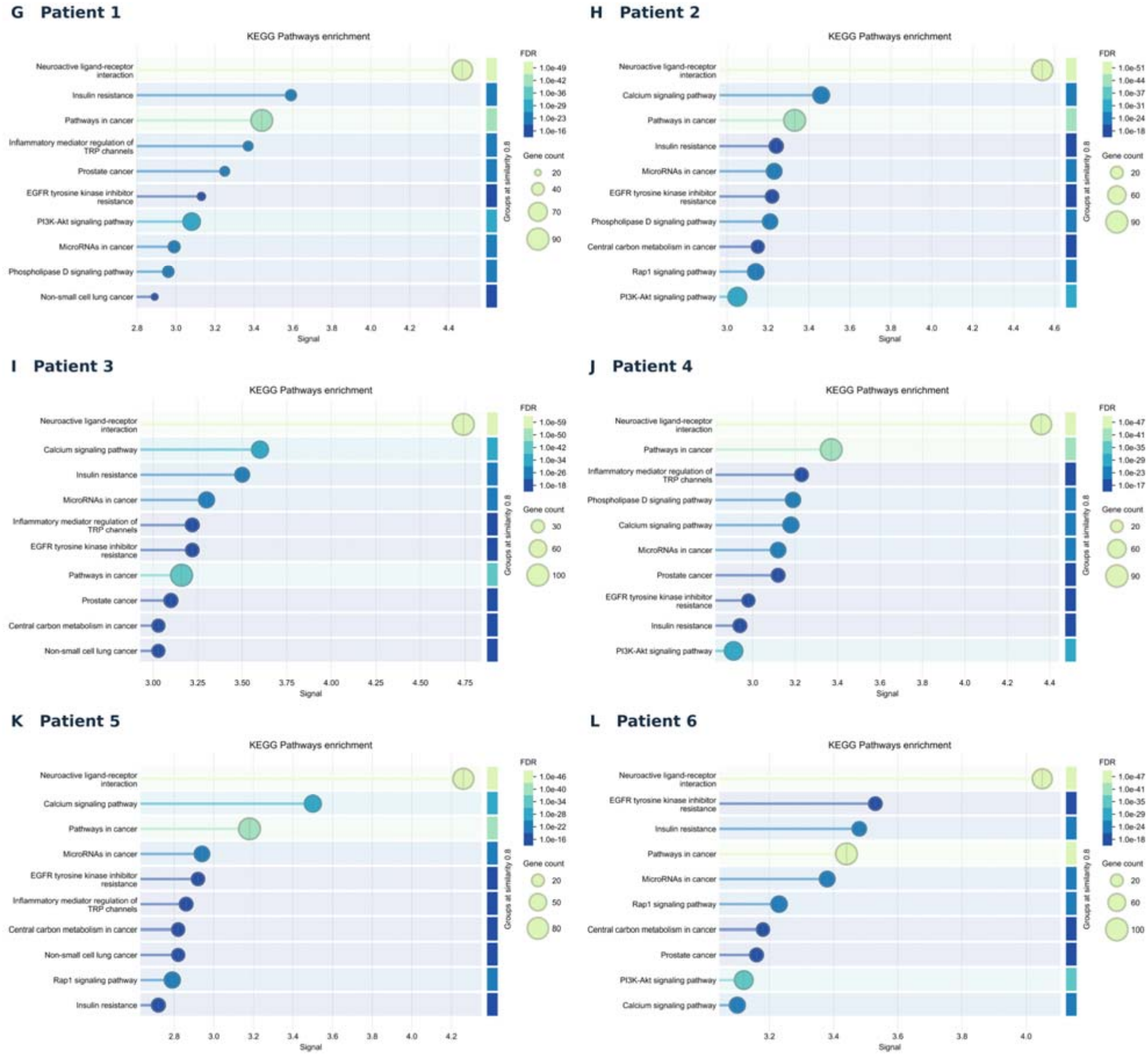
Paired lipid-class profiles and predicted-target annotations for six participants. A–F, protein-normalised totals for 25 lipid classes in matched lung and nodal specimens, in P1–P6 order. Red and blue show the higher and lower value for a class within that pair. Colours cannot be compared as effect sizes. G–L, ten ranked KEGG terms per participant, in the same order. Species with an absolute logL(node/pulmonary) ratio >1 supplied the structures used to predict targets. Bubble position, size and colour represent enrichment signal, mapped gene count and enrichment false-discovery rate. Right-hand bars denote term grouping at similarity 0.8. Each participant contributed one specimen per compartment. PT denotes primary tumour, except in P3, where it denotes the non-malignant pulmonary lesion.

P1 and P4 both had large, FDG-avid primary tumours, a negative sampled node and a partial primary response to chemoradiotherapy followed by consolidation immunotherapy. P1 subsequently developed contralateral lung and brain disease. P4 developed locoregional recurrence and liver metastases. Eighteen class totals were higher in the node in P1 and ten in P4. Triacylglycerols (TG), diacylglycerols (DG) and GM3 had the three largest node-to-primary ratios in both. Seven classes were higher in both primary tumours, including cholesteryl esters (CE), acylcarnitines and two lysophosphatidylcholine classes. Nine of the ten plotted KEGG terms overlapped. Neuroactive ligand–receptor interaction ranked first in both, while insulin resistance ranked higher in P1 and phospholipase D signalling higher in P4 (Figure 1A,D,G,J).

The two squamous carcinomas with tumour-positive sampled nodes illustrate the range within a single histology. In P2, all 25 classes were higher in the node. The largest node-to-primary ratios were 19.94 for TG, 14.26 for acylcarnitines and 9.75 for dihexosylceramides. P2 had a partial response to chemoradiotherapy, followed by bone and muscle metastases. In P6, only eight class totals were higher in the node. TG and CE were 7.31 and 7.17 times higher in the primary tumour, respectively. P6 received chemotherapy alone and developed locoregional progression. The two cases nevertheless shared nine of ten displayed KEGG terms (Figure 1B,F,H,L).

P5, who had adenocarcinoma with a tumour-positive node, had higher nodal totals for 14 classes, including TG, GM3 and trihexosylceramides (THC). CE, sphingomyelin and oxidised phosphatidylcholines showed the largest shifts towards the primary tumour. After chemoradiotherapy and consolidation immunotherapy, P5 experienced locoregional recurrence and further thoracic progression, with suspected renal and bone metastases. Calcium signalling and pathways in cancer ranked second and third in both P2 and P5. In P6, EGFR tyrosine-kinase-inhibitor resistance ranked second and calcium signalling tenth (Figure 1B,E,F,H,K,L). These are annotation ranks. No treatment response was inferred from them.

In P3, the non-malignant comparator, all 25 classes were higher in the sampled node than in the Aspergillus-associated lung lesion. The node-to-lesion ratios for TG, CE and acylcarnitines were 61.46, 32.28 and 23.24, respectively. P3 shared nine of ten displayed pathway terms with P5. Thus, neither an increase in all nodal class totals nor the predominance of neuroactive ligand–receptor interaction was confined to pairs with cancer (Figure 1C,I).

### Lipid differences in the three tumour-positive sampled nodes

The heatmap showed patient-dependent lipid profiles in paired primary tumours and tumour-positive nodes from P2, P5 and P6 (Figure 2A). Across all 306 measured species, 35 showed a consistent non-zero directional change in all three pairs: 29 were higher and six were lower in the nodes (Supplementary Table S1). The remaining 271 species showed opposing directions or at least one unchanged paired value. Consistently higher species included C16:0, C18:0 and C18:2 acylcarnitines, PC 35:0, LPE 18:3, LPC 14:0, and selected sphingomyelins and glycosphingolipids. The six consistently lower species were LPC 20:5, LPC(O-24:2), phosphatidylinositol (PI) 36:0, PI 36:1, PS 36:1 and FFA 22:5.

**Figure 2.**
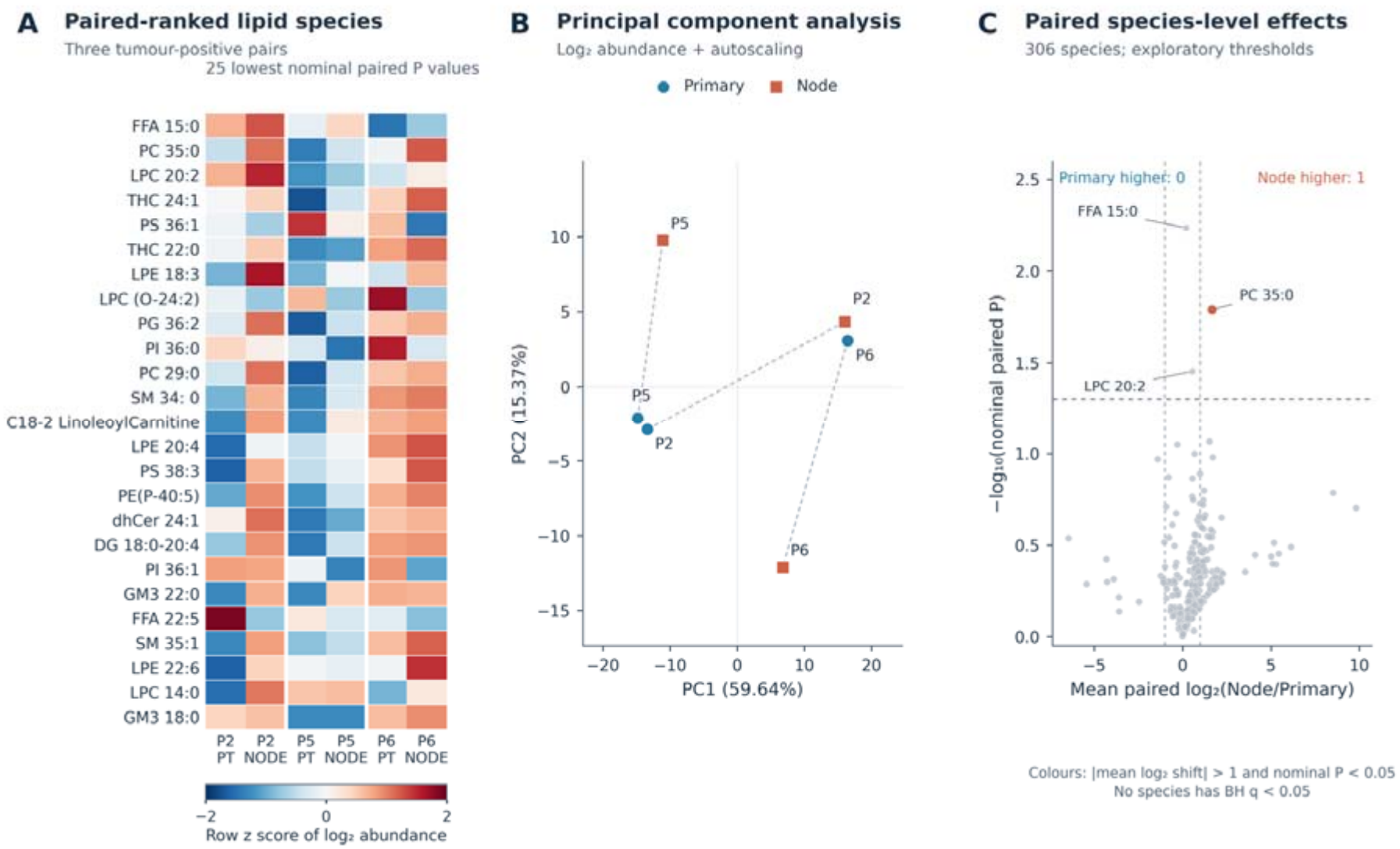
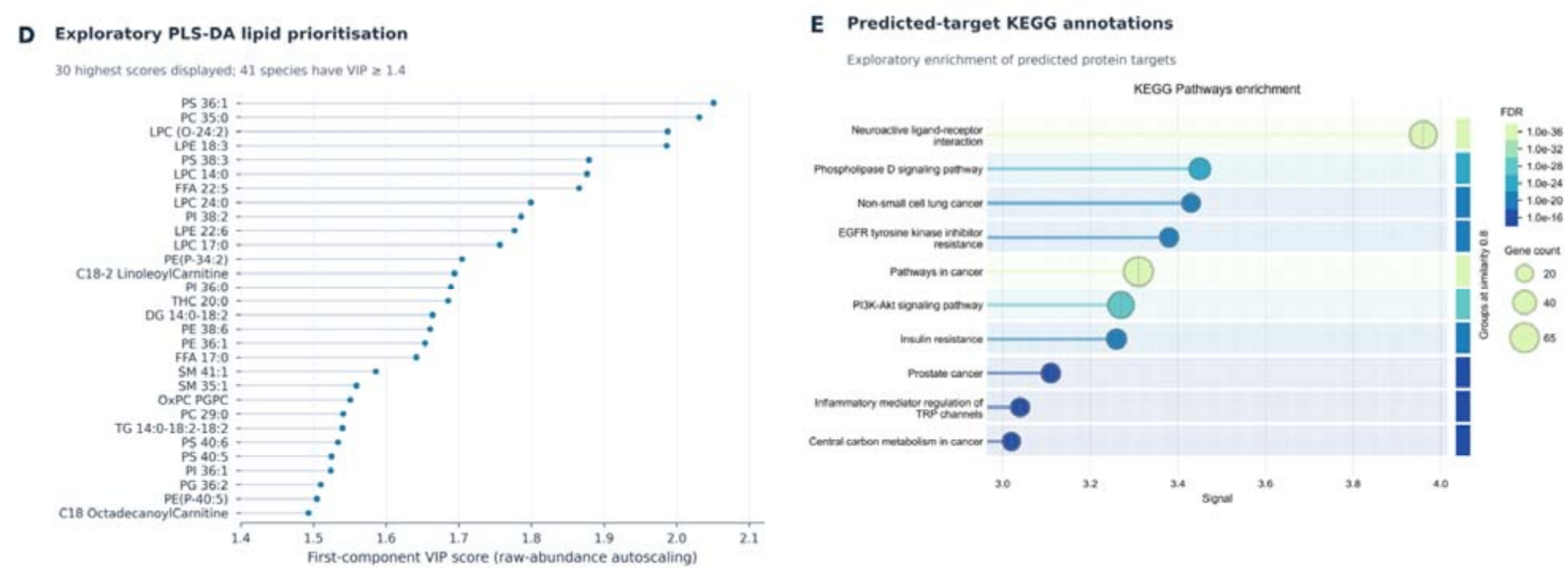
Primary tumours and matched tumour-positive nodes. A, row-standardised logL abundance for the 25 species with the smallest paired-test P values. B, principal components from all 306 logL-transformed, autoscaled species. Lines join specimens from one patient. C, mean paired logL(node/primary) versus −logLL nominal paired P. Dashed lines denote absolute mean shift >1 and P < 0.05. D, the 30 highest first-component PLS-DA VIP scores after autoscaling without log transformation. E, KEGG annotation of predicted targets for the 41 species with VIP ≥1.4. Position is enrichment signal, size is mapped gene count and colour is enrichment false-discovery rate. Three independent patient pairs (P2, P5 and P6).

The first two principal components accounted for 59.64% and 15.37% of variance in the six specimens (Figure 2B). PC 35:0 alone met both exploratory volcano thresholds (mean logL ratio 1.66, nominal P = 0.0162). FFA 15:0 and LPC 20:2 had nominal P < 0.05 with smaller mean effects (Figure 2C and Supplementary Figure S1). No species met q < 0.05 after adjustment across 306 tests (minimum q = 0.9385).

Forty-one species met the first-component PLS-DA threshold of VIP ≥1.4. Figure 2D shows the 30 highest scores. The predicted-target annotations for these 41 species are shown in Figure 2E.

### Lipid differences in the two histologically tumour-negative nodes

Across P1 and P4, 236 of 306 species had the same non-zero direction of change. Of these, 138 were higher and 98 lower in nodes. Sixty-nine species had opposing shifts and one had a zero shift in one pair (Figure 3A,B). Nodal increases included 39 TG and 13 DG species, while 20 CE species were higher in the primary tumours. Thirty-seven species met both nominal volcano criteria, including 27 higher in nodes and ten higher in primary tumours. None reached q < 0.05 (minimum q = 0.2709, Figure 3C and Supplementary Table S2).

**Figure 3.**
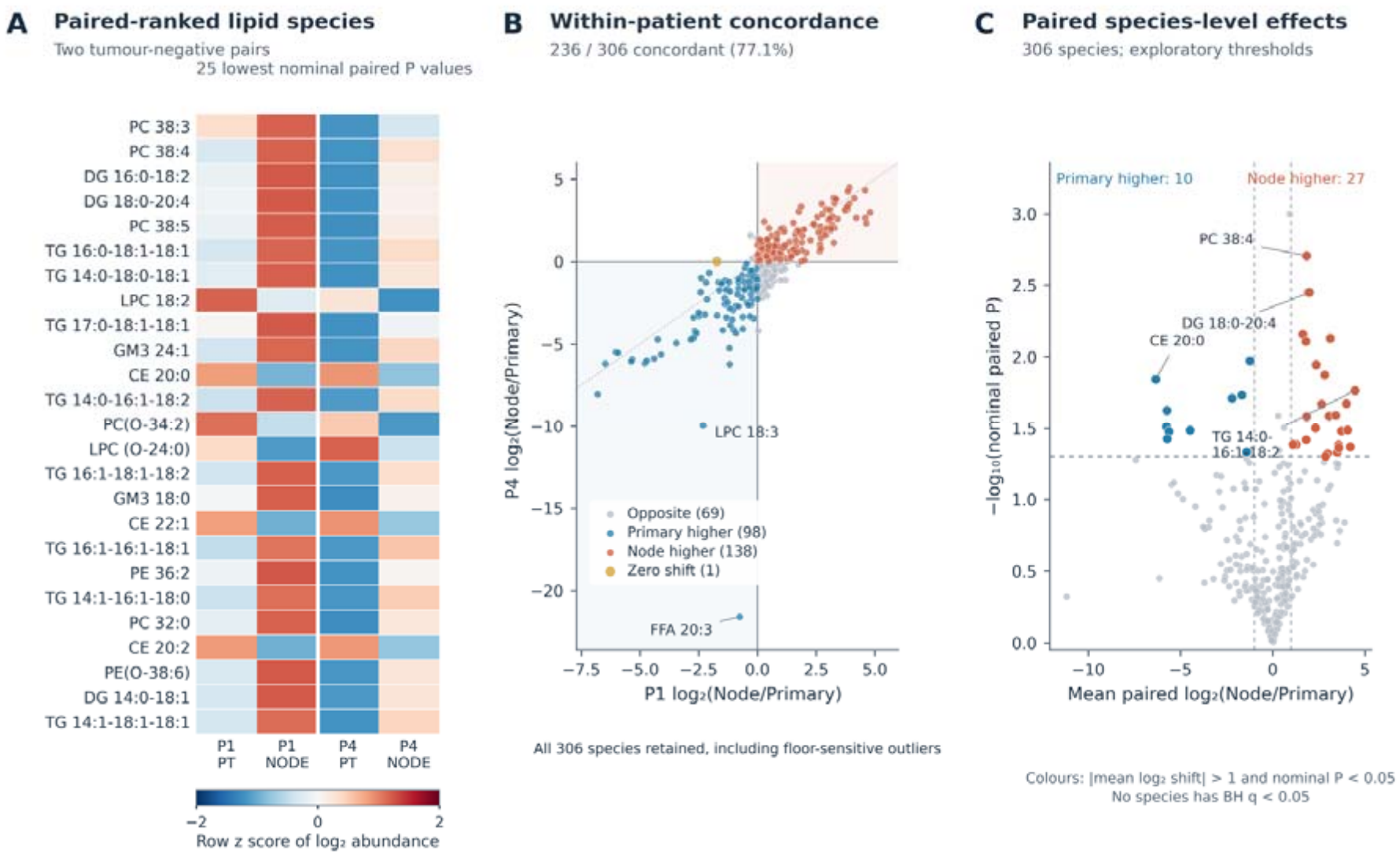
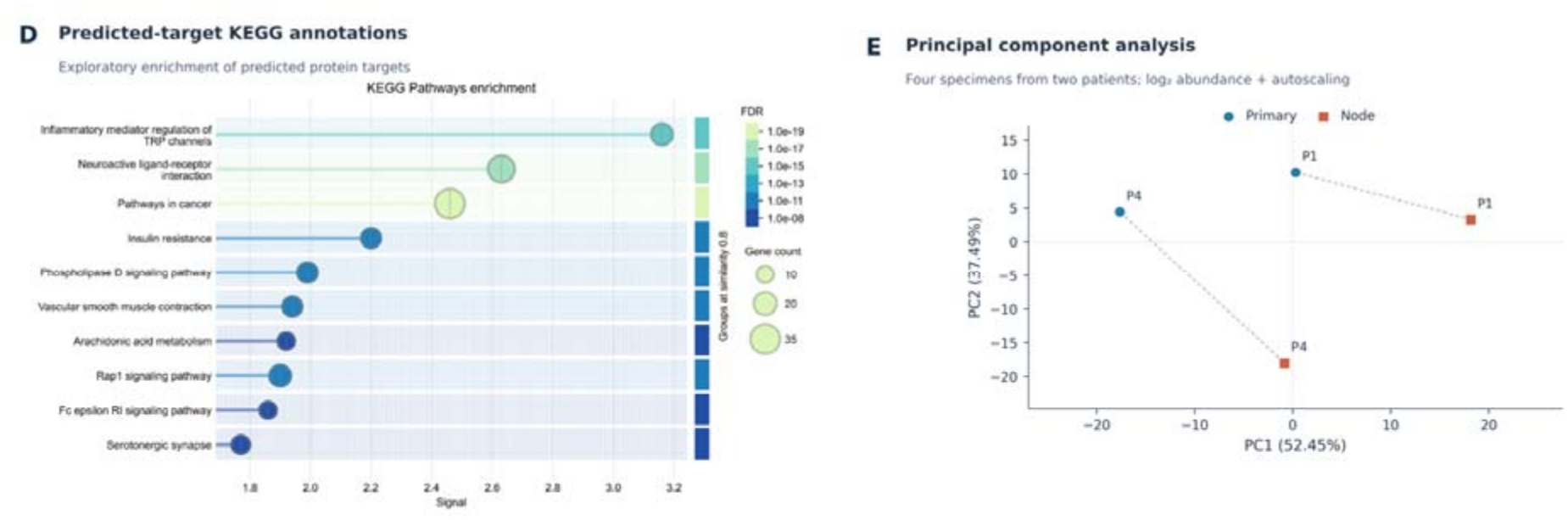
Primary tumours and matched histologically tumour-negative nodes. A, 25 species ranked by two-sided paired-test P, displayed as row-standardised logL abundances. B, paired-shift concordance across 306 species. C, mean paired logL(node/primary) versus −logLL nominal paired P. Dashed lines indicate absolute mean shift >1 and P < 0.05. D, KEGG terms for predicted targets of the 37 concordant species meeting both nominal thresholds. Bubble position, size and colour encode enrichment signal, mapped gene count and enrichment false-discovery rate. E, principal component analysis of all logL-transformed, autoscaled species. Lines link the two specimens from each patient. Two independent patient pairs (P1 and P4).

The 37 concordant species meeting both nominal volcano criteria supplied the input for the predicted-target analysis (Figure 3D). The first two principal components explained 52.45% and 37.49% of variance across the four specimens (Figure 3E).

### Shared and differently ranked KEGG annotations in the two nodal groups

Neuroactive ligand–receptor interaction, pathways in cancer and phospholipase D (PLD) signalling ranked among the five leading terms for both sets of predicted targets (Figures 2E and 3D). The first two ranked terms in tumour-positive pairs were neuroactive ligand–receptor interaction and PLD signalling, followed by NSCLC, EGFR tyrosine-kinase-inhibitor resistance and pathways in cancer. PI3K–Akt signalling ranked sixth. The remaining displayed terms included insulin resistance, prostate cancer, inflammatory mediator regulation of transient receptor potential (TRP) channels and central carbon metabolism in cancer.

Inflammatory mediator regulation of TRP channels led the tumour-negative profile, followed by neuroactive ligand–receptor interaction, pathways in cancer, insulin resistance and PLD signalling. The next five terms were vascular smooth-muscle contraction, arachidonic acid metabolism, Rap1 signalling, FcεRI signalling and serotonergic synapse (Figure 3D). Thus, a receptor- and lipid-signalling component recurred even when the sampled node contained no histological evidence of tumour. The corresponding lipid profiles differed. Selected long-chain acylcarnitines, PC 35:0 and glycosphingolipids rose in all three positive pairs, whereas nodal TG and DG increases and primary-tumour CE increases recurred in both negative pairs.

The rankings summarise two differently selected lipid lists. The positive-node analysis used 41 VIP-selected species, and the negative-node analysis used 37 directionally concordant species meeting nominal paired-effect criteria. An enrichment false-discovery rate refers to the representation of predicted proteins in a KEGG term. It does not establish a difference in pathway activity between groups, nor does it change the species-level multiple-testing result.

### Exploratory modelling of sampled-node pathology

The 25-class model classified two of three tumour-positive and both tumour-negative sampled nodes correctly. Accuracy was 0.80, balanced accuracy 0.83, AUC 0.83 and Brier score 0.234 (Figure 4A and Supplementary Table S3). The held-out probabilities for P2 and P5 were close to the 0.50 threshold (0.537 and 0.503). P6 was misclassified at 0.368. Across feature representations, performance depended on the operating threshold. For example, the 283-species model had AUC 1.00 but balanced accuracy 0.50 at C = 0.1 (Supplementary Figure S2 and Supplementary Table S4). Across the regularisation grid, the 25-class model gave balanced accuracy 0.67–0.83 (Supplementary Figure S3).

**Figure 4.**
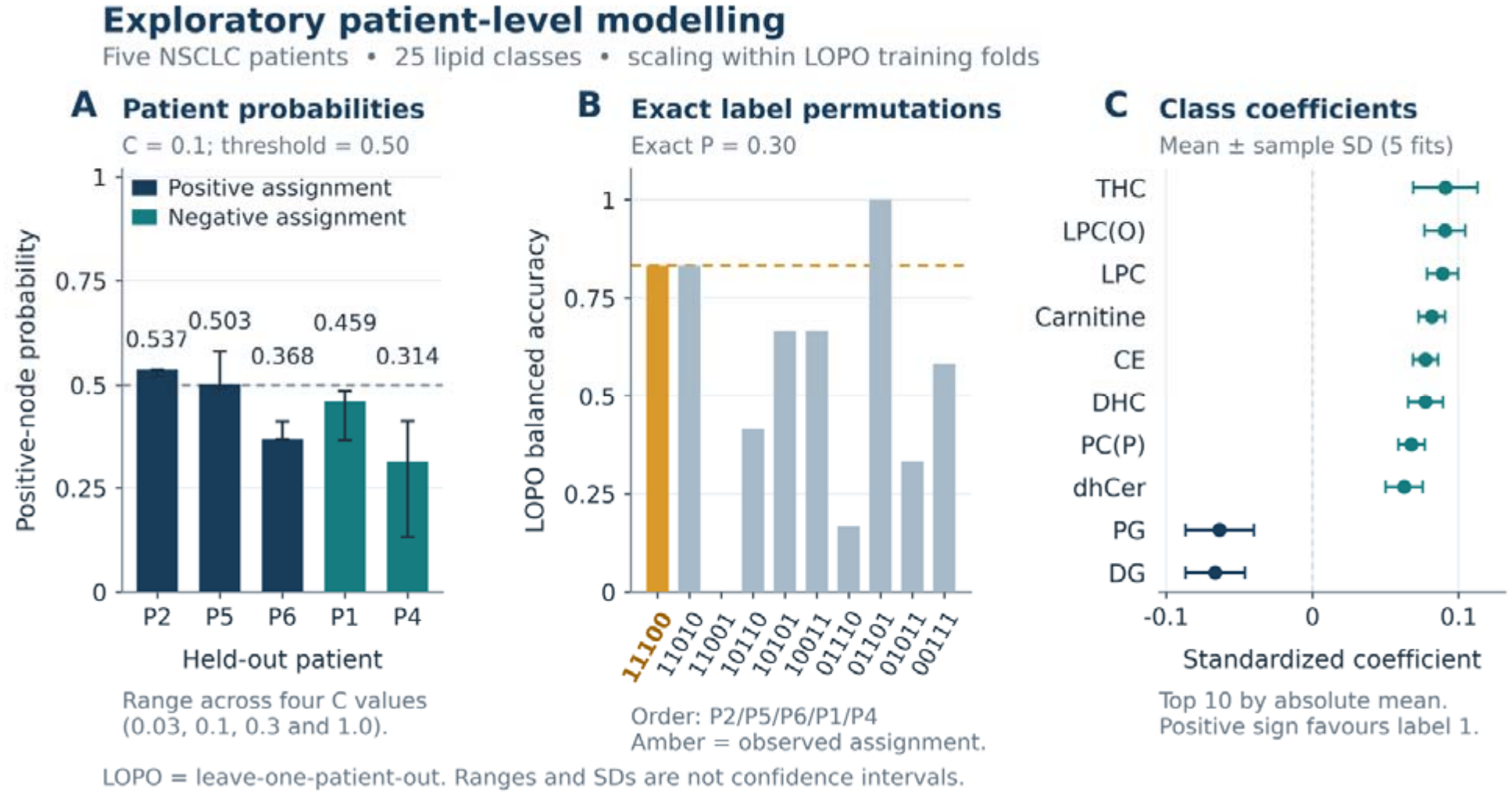
Leave-one-patient-out modelling of sampled-node histology. Five patients contributed one vector of 25 paired class shifts each. A, held-out probability at C = 0.1, with the range across C = 0.03, 0.1, 0.3 and 1.0. The line marks the 0.50 decision threshold. B, balanced accuracy for all ten possible label assignments, including the observed assignment. C, ten classes with the largest absolute mean standardised coefficient. Whiskers denote the sample standard deviation across the five overlapping training fits. Positive coefficients favour a tumour-positive node prediction. These are internal model estimates.

Three of ten possible label assignments achieved balanced accuracy at least as high as observed (exact P = 0.30). Four did so for AUC (exact P = 0.40, Figure 4B and Supplementary Table S5). The Euclidean pseudo-F test gave exact P = 0.60 for each representation. Across the five overlapping training folds, THC, LPC(O), LPC and acylcarnitines had the largest positive mean coefficients. DG and phosphatidylglycerol had the largest negative means (Figure 4C and Supplementary Table S6). These coefficients describe the fitted model and cannot establish independent biological effects.

### Sensitivity to the abundance floor and between-patient agreement

Twenty-three species reached the numerical floor in at least one NSCLC specimen (Supplementary Table S7). After their exclusion, 31 of 283 species were concordant across tumour-positive pairs and 218 of 283 across tumour-negative pairs, compared with 35 and 236 of 306, respectively, before exclusion (Supplementary Table S8). All 39 TG, 13 DG and 20 CE species described above remained. Reapplying the original selection rules retained 38 of 41 tumour-positive and 33 of 37 tumour-negative pathway inputs. Patient-level input sets and class directions showed some sensitivity. In P2, for example, FFA moved from slightly above to slightly below the primary value after the global exclusion (Supplementary Table S9).

Across all species, Pearson r for the paired-shift vectors was 0.781 for P1 versus P4 (Spearman ρ = 0.846). In the tumour-positive group, Pearson r ranged from −0.222 to 0.189 and Spearman ρ from −0.295 to 0.297. After floor exclusion, Pearson r changed sign for P2 versus P6 (0.094 to −0.264), while the P1–P4 association persisted (r = 0.887, ρ = 0.848, Supplementary Table S10). These are correlations across lipid features within specific patient pairs. The 306 features do not increase the number of independent patients.

## Discussion

The paired specimens reveal two features of regional NSCLC biology that are easy to conflate. Histologically tumour-negative nodes differed substantially from their matched primary tumours. Conversely, the three tumour-positive nodes varied markedly, even between patients with squamous carcinoma. For P2 all 25 class totals in the full dataset were higher in the node, whereas for P6 only eight were higher. Yet these cases shared nine of ten displayed pathway terms. The Aspergillus-associated non-malignant pair also showed increases in every nodal class total. Human NSCLC studies have documented substantial phospholipid remodelling in tumour relative to non-tumour lung^33^. Our results extend that comparison to a compartment with a different resident cell population and suggest that a shared pathway label can arise from quite different underlying lipid profiles.

The two negative-node pairs provide a particularly clear example. Thirty-nine TG and 13 DG species were higher in both nodes, while 20 CE species were higher in both primary tumours, including after excluding floor-affected features. TG can retain fatty acids in lipid droplets, while DG can arise during either glycerolipid synthesis or breakdown. In experimental cancer models exposed to acidic stress, TGF-β2 promoted CD36-dependent fatty-acid uptake, DGAT1-dependent lipid storage and survival after detachment^34^. The experiment offers a way to test the meaning of the human result. Measuring lipid uptake, incorporation into TG and mobilisation during detachment in the relevant cell populations would distinguish active substrate use from a larger pre-existing lipid pool. The opposite cholesterol responses previously observed in whole lung tumours and their macrophages make a cellular source particularly important for interpreting the CE pattern^11^.

The leading annotation in tumour-negative pairs, inflammatory mediator regulation of TRP channels, places calcium and stress signalling alongside these storage lipids. Individual channels have different effects. In Lewis lung carcinoma cells, the combination of TRPM8 and TRPA1 expression was associated with invasive behaviour and a stress-dependent autophagy response^35^. In another experimental setting, TRPM7 stimulation released vesicular zinc, disrupted autophagosome–lysosome fusion and suppressed tumour growth and metastasis^36^. These findings make channel identity, cell type and lysosomal function more informative follow-up measurements than a generic test for increased TRP expression. In a histologically negative node, immune, stromal and vascular cells are all plausible sources of the predicted-target signal.

Insulin resistance ranked fourth in the negative-node profile. The KEGG term contains nutrient-sensing and growth-factor machinery shared by several cell populations. It cannot establish systemic insulin resistance in either patient. IGF1R activation induced EMT and reduced EGFR-inhibitor sensitivity in NSCLC cell lines^37^. A different level of regulation operates in drug-tolerant cells, where a peptide encoded by circular IGF1R RNA restricted Parkin-dependent mitophagy through VDAC1 ubiquitination^38^. Similarly, a neuroactive ligand–receptor label can reflect receptors expressed outside neural tissue. Establishing the source in a node would require spatial localisation of the candidate receptor and a direct measurement of downstream signalling.

PLD signalling provides a closer biochemical link to the measured lipids because PLD hydrolyses phosphatidylcholine to phosphatidic acid. PC 35:0 was higher in all three positive nodes and was the only species there to meet both nominal volcano criteria. LPC 14:0 and LPE 18:3 also increased across these pairs, while LPC 20:5 decreased. None survived species-level multiplicity correction. In glucose-deprived cancer cells, PLD1-dependent autophagy supplied fatty acids from membrane phospholipids for mitochondrial oxidation^39^. In a separate model, phosphatidic acid promoted recruitment of mTORC1 to lysosomes^40^. These are distinct potential consequences of phospholipid turnover. Phosphatidic-acid measurements, labelled phosphatidylcholine and an autophagic flux assay could distinguish PLD-mediated hydrolysis from alternative routes such as lysophospholipid reacylation. The tissue data alone cannot assign a route, direction of flux or enzyme.

The EGFR-inhibitor-resistance term in the tumour-positive group illustrates why enrichment needs that mechanistic context. Altered ATG16L1 splicing has been linked to acquired EGFR-inhibitor resistance through impaired autophagy in NSCLC models^41,42^. In another system, PD-L1 promoted autophagy and gefitinib resistance through MAPK signalling^43^. Likewise, CCL2 promoted EMT and impaired autophagic flux in NSCLC models through PI3K–Akt–mTOR signalling^44^. A resistance label thus permits several biologically different explanations. Four patients in our cohort received definitive concurrent chemoradiotherapy, and P6 received chemotherapy alone. Their records provide the treatment context for the profiles. The pathway ranking is not a measurement of EGFR-inhibitor response in these patients.

Autophagic membrane traffic may also influence the duration of EMT signalling. Our work found that TGF-β1-induced migration and contraction in NSCLC cells depended in part on autophagy^14^. Receptor trafficking experiments subsequently linked the duration of SMAD2/3 signalling to internalisation and movement through endolysosomal compartments^17^. In KRAS/LKB1 co-mutated lung cancer models, autophagy-derived acetyl-CoA stabilised Snail through acetylation^45^. These observations connect membrane handling and metabolic recycling to epithelial plasticity by experimentally distinguishable routes. P4 carried reported KRAS, STK11 and TP53 alterations. Autophagy sustains metabolic flexibility in Kras-driven, Lkb1-deficient mouse lung tumours^46^, but a single patient’s genotype cannot explain the paired tissue lipid profile. P5 also had reported KRAS and TP53 variants. The available report does not establish that STK11 was wild type in P5.

Sphingolipids and acylcarnitines point to a related mitochondrial question. Selected sphingomyelins and glycosphingolipids increased across positive-node pairs. In lung cancer cells, changes in the ceramide profile after CERS6 depletion accompanied reduced migration and RAC1-positive membrane protrusions^12^. Our BCL2L13 preprint links impaired mitophagy to adhesion-dependent C16 and C24 sphingolipid remodelling in lung adenocarcinoma models^24^. Whether mitochondrial quality control precedes the lipid changes or responds to them remains open in the human specimens. Likewise, higher long-chain acylcarnitines could reflect increased fatty-acid delivery to mitochondria or incomplete oxidation. Measuring labelled fatty-acid oxidation and respiration together with mitochondrial turnover would distinguish these possibilities more directly than measuring acylcarnitine abundance alone.

Detachment survival is a practical endpoint for testing that distinction. In LKB1-deficient lung cancer cells, the PLAG1–GDH1–CaMKK2–AMPK pathway maintained energy production after loss of attachment^47^. In another model, ATF4 and NRF2 induced haem oxygenase 1 and protected detached cells from oxidative stress and anoikis^48^. Neither response can be inferred from an acylcarnitine or ceramide signal. Comparing attached and detached NSCLC cells with the lipidomics workflow already developed in our group^19^ would make it possible to assess whether a replicated lipid shift precedes altered flux, respiration or survival. An effect confined to cancer cells would have a different interpretation from one reproduced in lymphoid or stromal cells.

Clinical trajectories further constrain what can be concluded. P1 and P4 had histologically negative sampled nodes and later progressed at different sites. P1’s clinically involved station 4L was distinct from the negative station 7 specimen analysed. Among the positive pairs, different lipid profiles accompanied both locoregional and distant progression. These individual histories cannot attribute a subsequent metastasis or treatment response to a lipid. Quantitative tumour, lymphoid and stromal fractions were unavailable, and tissue acquisition, nodal station, necrosis, treatment exposure and inflammation could contribute to the observed shifts. The one non-malignant pair cannot define a healthy reference or separate tissue identity from inflammatory conditioning.

The analytical uncertainties are equally specific. Agreement across two patients is easier to obtain than agreement across three. No species met the adjusted threshold, and the limited structural resolution of some lipid assignments propagates into target prediction. Removing floor-affected features preserved most pathway inputs, but the targets and enrichment ranks were not recalculated. The five-patient model correctly classified four cases, yet three of ten possible label assignments attained at least its balanced accuracy. Small-sample validation can give highly variable estimates even with appropriate preprocessing^49^. Lipid classifiers developed for other clinical purposes have required much larger cohorts, independent testing and tissue localisation^50^. The present classifier provides no basis for assigning a new patient’s nodal status.

The immediate priority is to determine which paired differences replicate in prospectively collected stage III NSCLC. Sampling an involved and an uninvolved regional node from the same patient, alongside the primary tumour, would help separate local tumour involvement from the lung-to-node difference. Recording treatment timing, nodal station, tumour burden and cellular composition would make the comparison interpretable. Spatial lipid measurements could then identify the cells carrying a recurrent PC, acylcarnitine or CE signal and guide the functional experiments above. A separately designed stage IV cohort could test whether a regional finding extends to a particular distant metastatic site. This sequence gives the clinical and mechanistic work a common endpoint by identifying a reproducible change in a defined cell population whose metabolic consequences can be measured.

## Additional Information

### Acknowledgements

We thank the participants who contributed samples to this study.

### Authors’ contributions

Javad Alizadeh drafted the manuscript, reviewed the literature and coordinated sample collection. Kianoosh Naghibzadeh, Simone C. da Silva Rosa and Rui Vitorino performed the lipidomics analyses. Rui Vitorino proposed applying structure-informed lipid-to-target annotation in this study. Mahdi Akhavan, Sajjad Aftabi and Kianoosh Naghibzadeh performed the machine-learning analyses and developed the code. Amir Barzegar Behrooz contributed to manuscript drafting. Bhavya Bhushan prepared samples and contributed to lipidomics analysis. Fariba Fayazbakhsh, Mohsen Mohammad and Farhad Kohan provided clinical consultation, contributed to interpretation of the clinical context and critically reviewed the clinical aspects of the manuscript. Michael R. Mowat provided biochemical and signalling expertise. Naseer Ahmed reviewed the oncology records, compiled the patient-level imaging and treatment trajectories, and interpreted them alongside the pathology and lipid profiles. Amir Ravandi led the liquid chromatography–tandem mass spectrometry methodology and instrumental analysis and oversaw the lipidomics workflow. Biniam Kidane provided thoracic surgical oversight, monitored patients and coordinated patient recruitment. Saeid Ghavami conceived and led the project, supervised the research, coordinated the project and secured funding.

### Ethics approval and consent to participate

The study was approved by the University of Manitoba Biomedical Research Ethics Board on 9 October 2018 (HS21943 [B2018:066]). All participants provided written informed consent before enrolment. The study was conducted in accordance with the Declaration of Helsinki.

### Data availability

Supplementary Analysis 1 (NSCLC_Reproducibility_Package.zip) provides processed protein-normalised abundance data, scripts, software versions, checksums and reference outputs. Supplementary Methods S1 maps the outputs to the manuscript. The archive starts from the processed abundances and does not contain raw instrument files or the complete external target-prediction and enrichment exports. The scripts for exploratory modelling, numerical-floor sensitivity and patient-level correlations are available in the <u>public GitHub repository</u> as a downloadable archive (<u>NSCLC_CODE.zip</u>). Supplementary Information contains Figures S1–S3, Tables S1–S10 and Supplementary Methods S1.

### AI use declaration

The authors also used ChatGPT to assist with manuscript organisation, scientific and language editing, and cross-referencing. Its role in the analysis and figure preparation is described in the Methods. The authors take full responsibility for the analytical decisions, interpretation of the findings, and accuracy and integrity of the final manuscript.

## References

1. Bray, F., Laversanne, M., Sung, H., Ferlay, J., Siegel, R.L., Soerjomataram, I. et al. Global cancer statistics 2022: GLOBOCAN estimates of incidence and mortality worldwide for 36 cancers in 185 countries. CA Cancer J Clin 74, 229–263 (2024).

2. Hendriks, L.E.L., Remon, J., Faivre-Finn, C., Garassino, M.C., Heymach, J.V., Kerr, K.M. et al. Non-small-cell lung cancer. Nat Rev Dis Primers 10, 71 (2024).

3. Hendriks, L.E.L., Remon, J., Faivre-Finn, C., Garassino, M.C., Heymach, J.V., Kerr, K.M. et al. Author Correction: Non-small-cell lung cancer. Nat Rev Dis Primers 11, 3 (2025).

4. Chen, D., Liu, Y., Shi, D., Li, S., Wang, Y., Wang, Q. et al. Dissecting origin factors of lymph node metastasis in non-small cell lung cancer via multimodal omics. Nat Commun 17, 5162 (2026).

5. Zhang, Y., Zhu, W., Deng, C., Fu, F., Li, Y., Ye, T. et al. Single-cell and spatial transcriptome analyses reveal tumor immunometabolism in lymph node metastasis of lung cancer. Cancer Biol Med 23, 1418–1444 (2026).

6. Murthy, V., Katzman, D.P., Tsay, J.-C.J., Bessich, J.L., Michaud, G.C., Rafeq, S. et al. Tumor-draining lymph nodes demonstrate a suppressive immunophenotype in patients with non-small cell lung cancer assessed by endobronchial ultrasound-guided transbronchial needle aspiration: a pilot study. Lung Cancer 137, 94–99 (2019).

7. Yang, H., Sun, B., Ma, W., Fan, L., Xu, K., Jia, Y. et al. Multi-scale characterization of tumor-draining lymph nodes in resectable lung cancer treated with neoadjuvant immune checkpoint inhibitors. EBioMedicine 84, 104265 (2022).

8. Lee, C.-K., Jeong, S.-H., Jang, C., Bae, H., Kim, Y.H., Park, I. et al. Tumor metastasis to lymph nodes requires YAP-dependent metabolic adaptation. Science 363, 644–649 (2019).

9. Zhang, J., Zang, X., Jiao, P., Wu, J., Meng, W., Zhao, L. et al. Alterations of Ceramides, Acylcarnitines, GlyceroLPLs, and Amines in NSCLC Tissues. J Proteome Res 23, 4343–4358 (2024).

10. Cífková, E., Brumarová, R., Ovčačíková, M., Dobešová, D., Mičová, K., Kvasnička, A. et al. Lipidomic and metabolomic analysis reveals changes in biochemical pathways for non-small cell lung cancer tissues. Biochim Biophys Acta Mol Cell Biol Lipids 1867, 159082 (2022).

11. Hoppstädter, J., Dembek, A., Höring, M., Schymik, H.S., Dahlem, C., Sultan, A. et al. Dysregulation of cholesterol homeostasis in human lung cancer tissue and tumour-associated macrophages. EBioMedicine 72, 103578 (2021).

12. Suzuki, M., Cao, K., Kato, S., Mizutani, N., Tanaka, K., Arima, C. et al. CERS6 required for cell migration and metastasis in lung cancer. J Cell Mol Med 24, 11949–11959 (2020).

13. Wei, C., Dong, X., Lu, H., Tong, F., Chen, L., Zhang, R. et al. LPCAT1 promotes brain metastasis of lung adenocarcinoma by up-regulating PI3K/AKT/MYC pathway. J Exp Clin Cancer Res 38, 95 (2019).

14. Alizadeh, J., Glogowska, A., Thliveris, J., Kalantari, F., Shojaei, S., Hombach-Klonisch, S. et al. Autophagy modulates transforming growth factor beta 1 induced epithelial to mesenchymal transition in non-small cell lung cancer cells. Biochim Biophys Acta Mol Cell Res 1865, 749–768 (2018).

15. Alizadeh, J., Shojaei, S., Sepanjnia, A., Hashemi, M., Eftekharpour, E., Ghavami, S. Simultaneous Detection of Autophagy and Epithelial to Mesenchymal Transition in the Non-small Cell Lung Cancer Cells. Methods Mol Biol 1854, 87–103 (2019).

16. Trelford, C.B., Ng, E., Campbell, C.I., Di Guglielmo, G.M. p62/Sequestosome 1 regulates transforming growth factor beta signaling and epithelial to mesenchymal transition in A549 cells. Cell Signal 85, 110040 (2021).

17. Trelford, C.B., Di Guglielmo, G.M. Autophagy regulates transforming growth factor β signaling and receptor trafficking. Biochim Biophys Acta Mol Cell Res 1869, 119284 (2022).

18. Alizadeh, J., da Silva Rosa, S.C., Cordani, M., Ghavami, S. Evaluation of Mitochondrial Phagy (Mitophagy) in Human Non-small Adenocarcinoma Tumor Cells. Methods Mol Biol 2879, 261–273 (2025).

19. da Silva Rosa, S.C., Alizadeh, J., Vitorino, R., Surendran, A., Ravandi, A., Kidane, B., et al. A Lipidomics Approach to Determine the Role of Lipids and Its Crosstalk with Autophagy in Lung Cancer Metastasis. Methods Mol Biol 2879, 239–260 (2025).

20. Dai, K., Radin, D.P., Leonardi, D. PINK1 depletion sensitizes non-small cell lung cancer to glycolytic inhibitor 3-bromopyruvate: involvement of ROS and mitophagy. Pharmacol Rep 71, 1184–1189 (2019).

21. Li, Y., Chen, H., Xie, X., Yang, B., Wang, X., Zhang, J. et al. PINK1-Mediated Mitophagy Promotes Oxidative Phosphorylation and Redox Homeostasis to Induce Drug-Tolerant Persister Cancer Cells. Cancer Res 83, 398–413 (2023).

22. Jensen, S.A., Calvert, A.E., Volpert, G., Kouri, F.M., Hurley, L.A., Luciano, J.P. et al. Bcl2L13 is a ceramide synthase inhibitor in glioblastoma. Proc Natl Acad Sci U S A 111, 5682–5687 (2014).

23. Correction to Supporting Information for Jensen, et al., Bcl2L13 is a ceramide synthase inhibitor in glioblastoma. Proc Natl Acad Sci U S A 122, e2507673122 (2025).

24. Alizadeh, J., da Silva Rosa, S.C., Srivastava, A., Aghaei, M., Babaei, Z., Glogowska, A. et al. BCL2L13 attenuation links impaired mitophagy to epithelial plasticity and anoikis tolerance in lung adenocarcinoma. bioRxiv, Preprint posted online 31 August 2026, 10.64898/2026.08.28.747809 (2026).

25. Gilbert, C.R., Dust, C., Argento, A.C., Feller-Kopman, D., Gonzalez, A.V., Herth, F. et al. Acquisition and Handling of Endobronchial Ultrasound Transbronchial Needle Samples: An American College of Chest Physicians Clinical Practice Guideline. Chest 167, 899–909 (2025).

26. Liebisch, G., Fahy, E., Aoki, J., Dennis, E.A., Durand, T., Ejsing, C.S. et al. Update on LIPID MAPS classification, nomenclature, and shorthand notation for MS-derived lipid structures. J Lipid Res 61, 1539–1555 (2020).

27. Kopczynski, D., Ejsing, C.S., McDonald, J.G., Bamba, T., Baker, E.S., Bertrand-Michel, J. et al. The lipidomics reporting checklist a framework for transparency of lipidomic experiments and repurposing resource data. J Lipid Res 65, 100621 (2024).

28. Köfeler, H.C., Ahrends, R., Baker, E.S., Ekroos, K., Han, X., Hoffmann, N. et al. Recommendations for good practice in MS-based lipidomics. J Lipid Res 62, 100138 (2021).

29. Daina, A., Michielin, O., Zoete, V. SwissTargetPrediction: updated data and new features for efficient prediction of protein targets of small molecules. Nucleic Acids Res 47, W357–W364 (2019).

30. Szklarczyk, D., Gable, A.L., Lyon, D., Junge, A., Wyder, S., Huerta-Cepas, J. et al. STRING v11: protein-protein association networks with increased coverage, supporting functional discovery in genome-wide experimental datasets. Nucleic Acids Res 47, D607–D613 (2019).

31. Kanehisa, M., Furumichi, M., Sato, Y., Ishiguro-Watanabe, M., Tanabe, M. KEGG: integrating viruses and cellular organisms. Nucleic Acids Res 49, D545–D551 (2021).

32. Ambroise, C., McLachlan, G.J. Selection bias in gene extraction on the basis of microarray gene-expression data. Proc Natl Acad Sci U S A 99, 6562–6566 (2002).

33. Marien, E., Meister, M., Muley, T., Fieuws, S., Bordel, S., Derua, R. et al. Non-small cell lung cancer is characterized by dramatic changes in phospholipid profiles. Int J Cancer 137, 1539–1548 (2015).

34. Corbet, C., Bastien, E., Santiago de Jesus, J.P., Dierge, E., Martherus, R., Vander Linden, C., et al. TGFβ2-induced formation of lipid droplets supports acidosis-driven EMT and the metastatic spreading of cancer cells. Nat Commun 11, 454 (2020).

35. Du, G.-J., Li, J.-H., Liu, W.-J., Liu, Y.-H., Zhao, B., Li, H.-R. et al. The combination of TRPM8 and TRPA1 expression causes an invasive phenotype in lung cancer. Tumour Biol 35, 1251–1261 (2014).

36. Xing, Y., Wei, X., Wang, M.-M., Liu, Y., Sui, Z., Wang, X. et al. Stimulating TRPM7 suppresses cancer cell proliferation and metastasis by inhibiting autophagy. Cancer Lett 525, 179–197 (2022).

37. Zhou, J., Wang, J., Zeng, Y., Zhang, X., Hu, Q., Zheng, J. et al. Implication of epithelial-mesenchymal transition in IGF1R-induced resistance to EGFR-TKIs in advanced non-small cell lung cancer. Oncotarget 6, 44332–44345 (2015).

38. Wang, H., Liang, Y., Zhang, T., Yu, X., Song, X., Chen, Y. et al. C-IGF1R encoded by cIGF1R acts as a molecular switch to restrict mitophagy of drug-tolerant persister tumour cells in non-small cell lung cancer. Cell Death Differ 30, 2365–2381 (2023).

39. Cai, M., He, J., Xiong, J., Tay, L.W.R., Wang, Z., Rog, C. et al. Phospholipase D1-regulated autophagy supplies free fatty acids to counter nutrient stress in cancer cells. Cell Death Dis 7, e2448 (2016).

40. Frias, M.A., Mukhopadhyay, S., Lehman, E., Walasek, A., Utter, M., Menon, D. et al. Phosphatidic acid drives mTORC1 lysosomal translocation in the absence of amino acids. J Biol Chem 295, 263–274 (2020).

41. Hatat, A.-S., Benoit-Pilven, C., Pucciarelli, A., de Fraipont, F., Lamothe, L., Perron, P. et al. Altered splicing of ATG16-L1 mediates acquired resistance to tyrosine kinase inhibitors of EGFR by blocking autophagy in non-small cell lung cancer. Mol Oncol 16, 3490–3508 (2022).

42. Correction to “Altered splicing of ATG16-L1 mediates acquired resistance to tyrosine kinase inhibitors of EGFR by blocking autophagy in non-small cell lung cancer.” Mol Oncol 20, 1379–1380 (2026).

43. Li, N., Zuo, R., He, Y., Gong, W., Wang, Y., Chen, L. et al. PD-L1 induces autophagy and primary resistance to EGFR-TKIs in EGFR-mutant lung adenocarcinoma via the MAPK signaling pathway. Cell Death Dis 15, 555 (2024).

44. Xu, H., Wang, J., Al-Nusaif, M., Ma, H., Le, W. CCL2 promotes metastasis and epithelial-mesenchymal transition of non-small cell lung cancer via PI3K/Akt/mTOR and autophagy pathways. Cell Prolif 57, e13560 (2024).

45. Han, J.H., Kim, Y.K., Kim, H., Lee, J., Oh, M.J., Kim, S.B. et al. Snail acetylation by autophagy-derived acetyl-coenzyme A promotes invasion and metastasis of KRAS-LKB1 co-mutated lung cancer cells. Cancer Commun (Lond) 42, 716–749 (2022).

46. Bhatt, V., Khayati, K., Hu, Z.S., Lee, A., Kamran, W., Su, X. et al. Autophagy modulates lipid metabolism to maintain metabolic flexibility for Lkb1-deficient Kras-driven lung tumorigenesis. Genes Dev 33, 150–165 (2019).

47. Jin, L., Chun, J., Pan, C., Kumar, A., Zhang, G., Ha, Y. et al. The PLAG1-GDH1 Axis Promotes Anoikis Resistance and Tumor Metastasis through CamKK2-AMPK Signaling in LKB1-Deficient Lung Cancer. Mol Cell 69, 87–99.e7 (2018).

48. Dey, S., Sayers, C.M., Verginadis, I.I., Lehman, S.L., Cheng, Y., Cerniglia, G.J. et al. ATF4-dependent induction of heme oxygenase 1 prevents anoikis and promotes metastasis. J Clin Invest 125, 2592–2608 (2015).

49. Vabalas, A., Gowen, E., Poliakoff, E., Casson, A.J. Machine learning algorithm validation with a limited sample size. PLoS One 14, e0224365 (2019).

50. Wang, G., Qiu, M., Xing, X., Zhou, J., Yao, H., Li, M. et al. Lung cancer scRNA-seq and lipidomics reveal aberrant lipid metabolism for early-stage diagnosis. Sci Transl Med 14, eabk2756 (2022).

