## Supplementary Information for "Paired lipid profiles and clinical trajectories in non-small cell lung cancer: primary tumours and mediastinal lymph nodes"

Supplementary Information (DOCX). Figures S1–S3 and Tables S1–S10 show paired lipid shifts, patient-level predictions and sensitivity analyses. Supplementary Methods S1 describes the computational workflow. Supplementary Analysis 1 (ZIP) contains processed abundances, scripts and reference outputs for the paired analyses, numerical-floor sensitivity and classification.

Patients are designated by arbitrary study numbers. Direct identifiers and nonessential potentially identifying details have been omitted. P1–P6 abbreviate Patient 1–Patient 6, respectively.

Sample preparation and statistical analysis. Samples were prepared at equal protein concentrations, and lipid abundances were normalised to the protein concentration of each sample. Paired calculations used these protein-normalised abundances to obtain patient-level $\log_2(\text{Node/Primary})$ effects. Two-sided paired t-tests were applied to $\log_2$-transformed matched abundances, and Benjamini–Hochberg (BH) correction was performed across all 306 species separately within each sampled-node-status group. Nominal $P < 0.05$ is exploratory; $q < 0.05$ is the multiplicity-adjusted criterion. Machine-learning analyses used one row per patient with non-small cell lung cancer (NSCLC) and were evaluated using exact label permutations. External validation was not performed.

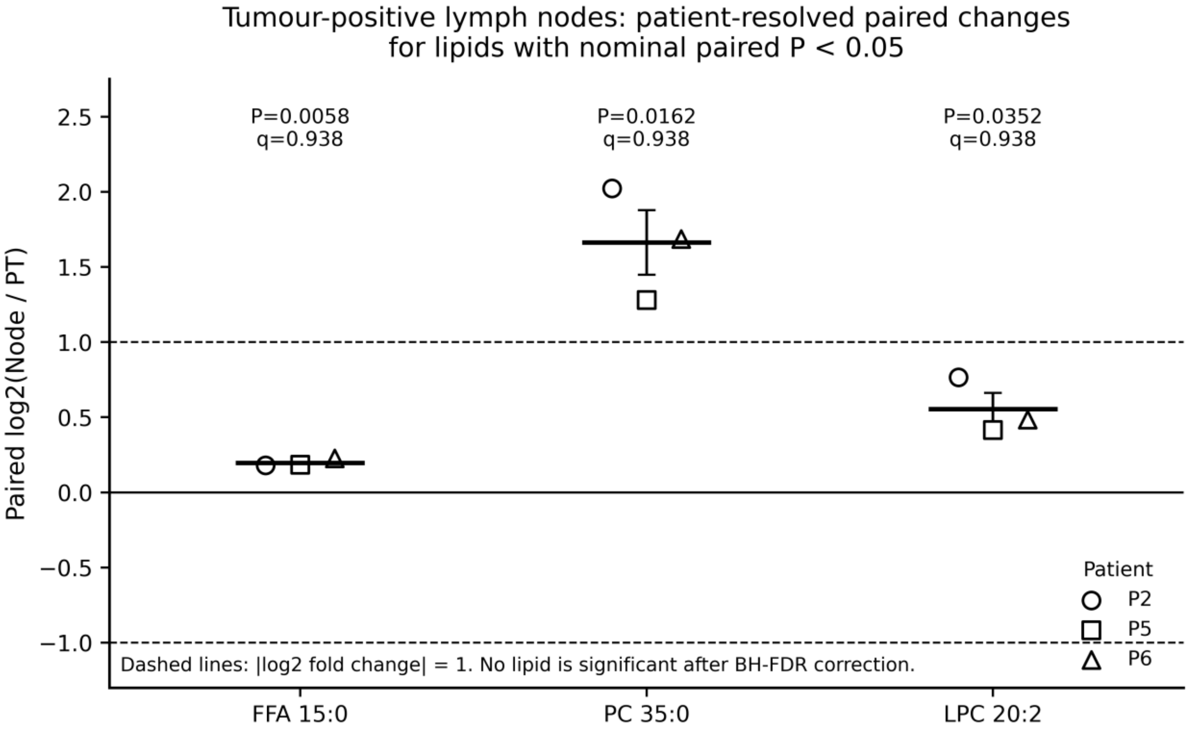


**Supplementary Figure S1. Patient-resolved paired changes for lipids with nominal paired $P < 0.05$ in tumour-positive lymph nodes**

Figure S1. Individual points show the $\log_2(\text{Node/Primary})$ ratios of protein-normalised lipid abundances for Patients 2, 5 and 6; bars show mean ± standard error of the mean (SEM). In the paired-log analysis, PC 35:0 was the only feature meeting both $|\text{mean paired } \log_2(\text{Node/Primary})| > 1$ and nominal $P < 0.05$, but no lipid in the node-positive group survived BH correction. FFA 15:0 and LPC 20:2 had nominal $P < 0.05$ with smaller mean paired effects (Supplementary Table S1).

**Exploratory PLS-DA.** Partial least-squares discriminant analysis (PLS-DA) relates lipid measurements to predefined tissue labels. Variable importance in projection (VIP) scores describe model contributions, not statistical significance.

Six specimens from three paired patients were autoscaled without log transformation; first-component VIP $\geq 1.4$ selected 41 lipids from the node-positive group. The same-data recalculation checked computational agreement only. Thirty-seven lipids from the node-negative group instead met concordance, $|\text{mean paired } \log_2(\text{Node/Primary})| > 1$ and nominal paired $P < 0.05$. These rules define exploratory input sets whose Kyoto Encyclopedia of Genes and Genomes (KEGG) rankings cannot establish between-group differences in pathway activity.

Structure-based annotation. Human Metabolome Database structures encoded as SMILES (simplified molecular-input line-entry system) were used for SwissTargetPrediction human target prediction and STRING-based KEGG enrichment (see “Statistical analysis and predicted-target annotation” in the main Methods). Predictions depend on submitted structures; sum-composition or partial acyl-chain annotations do not identify unique lipid isomers. STRING’s 0.700 threshold concerns protein associations, not SwissTargetPrediction probabilities. Enrichment false-discovery rates apply to predicted-target pathways, separately from Benjamini–Hochberg correction of lipid tests. These annotations generate hypotheses about candidate biological contexts; they do not demonstrate lipid–protein binding or pathway activity. Floor-sensitivity checks examined lipid inputs without repeating target prediction or enrichment.

### Supplementary Table S1. All 35 lipid species with concordant direction across the three tumour-positive node/primary pairs

Positive values indicate higher protein-normalised abundance in the tumour-positive node. The paired-log criterion is $|\text{mean paired } \log_2(\text{Node/Primary})| > 1$ together with nominal $P < 0.05$. No feature was significant after BH correction at $q < 0.05$. PT denotes the primary lung-tumour specimen; FC denotes fold change. Shift denotes $\log_2(\text{node/primary tumour})$. Geom. FC denotes the geometric mean fold change.

| Lipid | P2 shift | P5 shift | P6 shift | Mean shift | Geom. FC | Direction | Paired P | BH q | Nominal criteria |
| --- | --- | --- | --- | --- | --- | --- | --- | --- | --- |
| C18-2 LinoleoylCarnitine | 14.49 | 9.97 | 1.06 | 8.51 | 363.65 | Higher in node | 0.1637 | 0.9385 | No |
| THC 24:0 | 1.95 | 15.55 | 0.88 | 6.13 | 69.91 | Higher in node | 0.3239 | 0.9385 | No |
| dhCer 18:0 | 1.37 | 12.77 | 1.35 | 5.17 | 35.93 | Higher in node | 0.3072 | 0.9385 | No |
| LPC 14:0 | 4.46 | 0.12 | 2.00 | 2.19 | 4.57 | Higher in node | 0.2235 | 0.9385 | No |
| LPE 18:3 | 2.91 | 1.00 | 1.22 | 1.71 | 3.27 | Higher in node | 0.1048 | 0.9385 | No |
| PC 35:0 | 2.02 | 1.28 | 1.69 | 1.66 | 3.17 | Higher in node | 0.0162 | 0.9385 | Yes |
| C16 HexadecanoylCarnitine | 3.96 | 0.42 | 0.61 | 1.66 | 3.16 | Higher in node | 0.2858 | 0.9385 | No |
| PE 36:5 | 4.10 | 0.33 | 0.40 | 1.61 | 3.05 | Higher in node | 0.3260 | 0.9385 | No |
| SM 37:2 | 3.60 | 1.00 | 0.19 | 1.60 | 3.03 | Higher in node | 0.2605 | 0.9385 | No |
| C18 OctadecanoylCarnitine | 3.65 | 0.26 | 0.69 | 1.53 | 2.90 | Higher in node | 0.2860 | 0.9385 | No |
| THC 24:1 | 0.80 | 2.41 | 1.33 | 1.51 | 2.85 | Higher in node | 0.0858 | 0.9385 | No |
| SM 35:1 | 2.69 | 0.41 | 0.72 | 1.27 | 2.41 | Higher in node | 0.2168 | 0.9385 | No |
| PE(P-40:6) | 2.54 | 0.90 | 0.19 | 1.21 | 2.31 | Higher in node | 0.2253 | 0.9385 | No |
| SM 34: 0 | 2.09 | 1.32 | 0.20 | 1.20 | 2.30 | Higher in node | 0.1590 | 0.9385 | No |
| SM 33:1 | 2.65 | 0.19 | 0.69 | 1.18 | 2.26 | Higher in node | 0.2580 | 0.9385 | No |
| PE(P-40:5) | 2.27 | 0.90 | 0.33 | 1.17 | 2.25 | Higher in node | 0.1798 | 0.9385 | No |
| DG 18:0-20:4 | 2.12 | 1.26 | 0.08 | 1.15 | 2.22 | Higher in node | 0.1904 | 0.9385 | No |
| PG 36:2 | 1.45 | 1.30 | 0.21 | 0.99 | 1.98 | Higher in node | 0.1286 | 0.9385 | No |
| dhCer 24:1 | 1.92 | 0.78 | 0.24 | 0.98 | 1.97 | Higher in node | 0.1874 | 0.9385 | No |

| Lipid | P2 shift | P5 shift | P6 shift | Mean shift | Geom. FC | Direction | Paired P | BH q | Nominal criteria |
| --- | --- | --- | --- | --- | --- | --- | --- | --- | --- |
| Cer 24:0 | 2.15 | 0.28 | 0.47 | 0.97 | 1.96 | Higher in node | 0.2451 | 0.9385 | No |
| PE(O-38:4) | 1.81 | 0.43 | 0.26 | 0.83 | 1.78 | Higher in node | 0.2314 | 0.9385 | No |
| THC 22:0 | 1.09 | 0.30 | 0.62 | 0.67 | 1.59 | Higher in node | 0.1003 | 0.9385 | No |
| PS 38:3 | 1.16 | 0.17 | 0.46 | 0.60 | 1.51 | Higher in node | 0.1785 | 0.9385 | No |
| PE(O-38:5) | 1.55 | 0.15 | 0.05 | 0.58 | 1.50 | Higher in node | 0.3513 | 0.9385 | No |
| LPC 20:2 | 0.77 | 0.42 | 0.49 | 0.56 | 1.47 | Higher in node | 0.0352 | 0.9385 | No |
| PC 29:0 | 0.84 | 0.72 | 0.10 | 0.56 | 1.47 | Higher in node | 0.1366 | 0.9385 | No |
| LPE 20:4 | 1.06 | 0.30 | 0.26 | 0.54 | 1.45 | Higher in node | 0.1718 | 0.9385 | No |
| LPC 18:1 | 1.25 | 0.05 | 0.02 | 0.44 | 1.36 | Higher in node | 0.3884 | 0.9385 | No |
| FFA 15:0 | 0.18 | 0.18 | 0.23 | 0.20 | 1.15 | Higher in node | 0.0058 | 0.9385 | No |
| LPC 20:5 | -0.22 | -0.74 | -11.97 | -4.31 | 0.05 | Higher in PT | 0.3776 | 0.9385 | No |
| LPC (O-24:2) | -0.58 | -1.32 | -2.32 | -1.41 | 0.38 | Higher in PT | 0.1074 | 0.9385 | No |
| PI 36:1 | -0.03 | -1.08 | -1.69 | -0.93 | 0.52 | Higher in PT | 0.1952 | 0.9385 | No |
| PI 36:0 | -0.22 | -0.81 | -1.35 | -0.80 | 0.58 | Higher in PT | 0.1344 | 0.9385 | No |
| FFA 22:5 | -0.79 | -0.15 | -0.18 | -0.37 | 0.77 | Higher in PT | 0.2114 | 0.9385 | No |
| PS 36:1 | -0.13 | -0.30 | -0.46 | -0.30 | 0.81 | Higher in PT | 0.0891 | 0.9385 | No |

Data note. Values equal to 0.000001 were retained in the paired analysis; very large individual $\log_2$ ratios involving these values are sensitive to the lower numerical bound. This numerical floor was not treated as a validated detection or quantification limit. Sensitivity of descriptive findings and pathway input sets to their exclusion is reported in Supplementary Tables S8 and S9.

### Supplementary Table S2. Species meeting the paired-log nominal criteria in histologically tumour-negative sampled nodes

The table lists 27 species higher in nodes and ten higher in primary lung-tumour specimens meeting $|\text{mean paired } \log_2(\text{Node/Primary})| > 1$ and nominal $P < 0.05$. None remained significant after BH correction at $q < 0.05$. Patient-level shifts and paired-log summary statistics are provided for each species. Shift denotes $\log_2(\text{node/primary tumour})$. Geom. FC denotes the geometric mean fold change.

| Lipid | P1 shift | P4 shift | Mean shift | Geom. FC | Direction | Paired P | BH q | $q < 0.05$ |
| --- | --- | --- | --- | --- | --- | --- | --- | --- |
| TG 14:0-16:1-18:2 | 4.58 | 4.34 | 4.46 | 22.00 | Higher in node | 0.0171 | 0.3584 | No |
| TG 14:0-16:1-18:1 | 3.91 | 4.48 | 4.19 | 18.31 | Higher in node | 0.0429 | 0.3584 | No |
| TG 14:1-18:1-18:1 | 3.85 | 4.27 | 4.06 | 16.65 | Higher in node | 0.0327 | 0.3584 | No |
| TG 16:1-18:1-18:2 | 4.12 | 3.85 | 3.99 | 15.84 | Higher in node | 0.0212 | 0.3584 | No |
| TG 14:0-16:0-18:2 | 3.91 | 3.52 | 3.72 | 13.16 | Higher in node | 0.0332 | 0.3584 | No |
| TG 18:1-18:1-18:2 | 3.83 | 3.34 | 3.58 | 11.98 | Higher in node | 0.0436 | 0.3584 | No |
| TG 16:0-16:1-18:1 | 3.33 | 3.81 | 3.57 | 11.89 | Higher in node | 0.0425 | 0.3584 | No |
| TG 18:1-18:1-18:1 | 3.33 | 3.80 | 3.57 | 11.84 | Higher in node | 0.0416 | 0.3584 | No |
| TG 14:0-16:0-18:1 | 3.74 | 3.23 | 3.49 | 11.22 | Higher in node | 0.0469 | 0.3584 | No |
| TG 16:1-16:1-18:1 | 3.27 | 3.55 | 3.41 | 10.65 | Higher in node | 0.0256 | 0.3584 | No |

| Lipid | P1 shift | P4 shift | Mean shift | Geom. FC | Direction | Paired P | BH q | q < 0.05 |
|---|---|---|---|---|---|---|---|---|
| TG 16:0-18:1-18:1 | 3.08 | 3.15 | 3.11 | 8.65 | Higher in node | 0.0074 | 0.3405 | No |
| TG 14:1-16:1-18:0 | 2.93 | 3.17 | 3.05 | 8.28 | Higher in node | 0.0259 | 0.3584 | No |
| TG 15:0-18:1-18:1 | 3.20 | 2.75 | 2.98 | 7.87 | Higher in node | 0.0477 | 0.3584 | No |
| FFA 18:3 | 3.08 | 2.63 | 2.86 | 7.26 | Higher in node | 0.0499 | 0.3584 | No |
| GM3 24:1 | 2.75 | 2.87 | 2.81 | 7.03 | Higher in node | 0.0134 | 0.3584 | No |
| GM3 18:0 | 2.55 | 2.73 | 2.64 | 6.25 | Higher in node | 0.0214 | 0.3584 | No |
| TG 17:0-18:1-18:1 | 2.39 | 2.30 | 2.34 | 5.08 | Higher in node | 0.0113 | 0.3584 | No |
| DG 14:0-18:1 | 2.43 | 2.20 | 2.32 | 4.98 | Higher in node | 0.0317 | 0.3584 | No |
| DG 18:0-20:4 | 1.98 | 1.96 | 1.97 | 3.93 | Higher in node | 0.0035 | 0.2709 | No |
| DG 16:0-18:2 | 1.92 | 1.90 | 1.91 | 3.76 | Higher in node | 0.0035 | 0.2709 | No |
| PC 32:0 | 1.76 | 1.91 | 1.83 | 3.56 | Higher in node | 0.0261 | 0.3584 | No |
| PC 38:4 | 1.82 | 1.83 | 1.83 | 3.55 | Higher in node | 0.0020 | 0.2709 | No |
| DG 16:1-18:1 | 1.70 | 1.91 | 1.81 | 3.50 | Higher in node | 0.0383 | 0.3584 | No |
| TG 14:0-18:0-18:1 | 1.78 | 1.82 | 1.80 | 3.48 | Higher in node | 0.0078 | 0.3405 | No |
| PC 38:5 | 1.61 | 1.65 | 1.63 | 3.10 | Higher in node | 0.0069 | 0.3405 | No |
| GM3 16:0 | 1.35 | 1.18 | 1.26 | 2.40 | Higher in node | 0.0413 | 0.3584 | No |
| PI 38:4 | 1.17 | 1.02 | 1.10 | 2.14 | Higher in node | 0.0413 | 0.3584 | No |
| CE 20:0 | -6.49 | -6.20 | -6.34 | 0.01 | Higher in PT | 0.0143 | 0.3584 | No |
| CE 20:2 | -6.04 | -5.48 | -5.76 | 0.02 | Higher in PT | 0.0309 | 0.3584 | No |
| CE 22:1 | -5.95 | -5.52 | -5.74 | 0.02 | Higher in PT | 0.0237 | 0.3584 | No |
| CE 22:4 | -5.38 | -6.06 | -5.72 | 0.02 | Higher in PT | 0.0376 | 0.3584 | No |
| CE 20:3 | -5.33 | -5.92 | -5.63 | 0.02 | Higher in PT | 0.0334 | 0.3584 | No |
| CE 17:0 | -4.25 | -4.71 | -4.48 | 0.04 | Higher in PT | 0.0328 | 0.3584 | No |
| LPC (O-24:0) | -2.15 | -2.28 | -2.21 | 0.22 | Higher in PT | 0.0194 | 0.3584 | No |
| PC(O-34:2) | -1.64 | -1.73 | -1.68 | 0.31 | Higher in PT | 0.0185 | 0.3584 | No |
| LPC 20:5 | -1.53 | -1.32 | -1.43 | 0.37 | Higher in PT | 0.0465 | 0.3584 | No |
| LPC 18:2 | -1.22 | -1.26 | -1.24 | 0.42 | Higher in PT | 0.0106 | 0.3584 | No |

### Supplementary machine-learning methods

The supervised analysis included only the five NSCLC patients, all of whom had tumour-positive primary specimens. Patients 1, 2 and 6 had lung squamous cell carcinoma, and Patients 4 and 5 had lung adenocarcinoma. P2, P5 and P6 had pathologically confirmed tumour-positive sampled nodes, and P1 and P4 had histologically tumour-negative sampled nodes. P1’s analysed primary specimen was lung-tumour tissue, and P6’s analysed node was the tumour-positive station 7 lymph node. Visible blood was removed from both specimen types before homogenisation. Residual blood was not quantified. P3 was excluded because this patient had Aspergillus-associated non-malignant pulmonary disease. Predictors were calculated from protein-normalised abundances. Class-level predictors were $\log_2$ of the summed nodal abundance divided by the summed primary-site abundance; species-level predictors used the corresponding individual lipid ratios. Model predictions were evaluated against the sampled-node pathology labels.

The prespecified primary representation contained 25 lipid-class shifts. An L2-penalised logistic model with $C = 0.1$ and balanced class weights was evaluated by leave-one-patient-out (LOPO) cross-validation. Predictor standardisation was fitted inside each training fold after calculation of the paired shifts. All ten possible assignments of three positive and two negative labels were enumerated exactly. Sensitivity analyses varied $C$ from 0.01 to 10 and compared 25 class totals, all 306 species, and 283 species after excluding any species with a value at the 0.000001 numerical floor. Clinical data were not used as model predictors because five patients cannot support covariate adjustment.

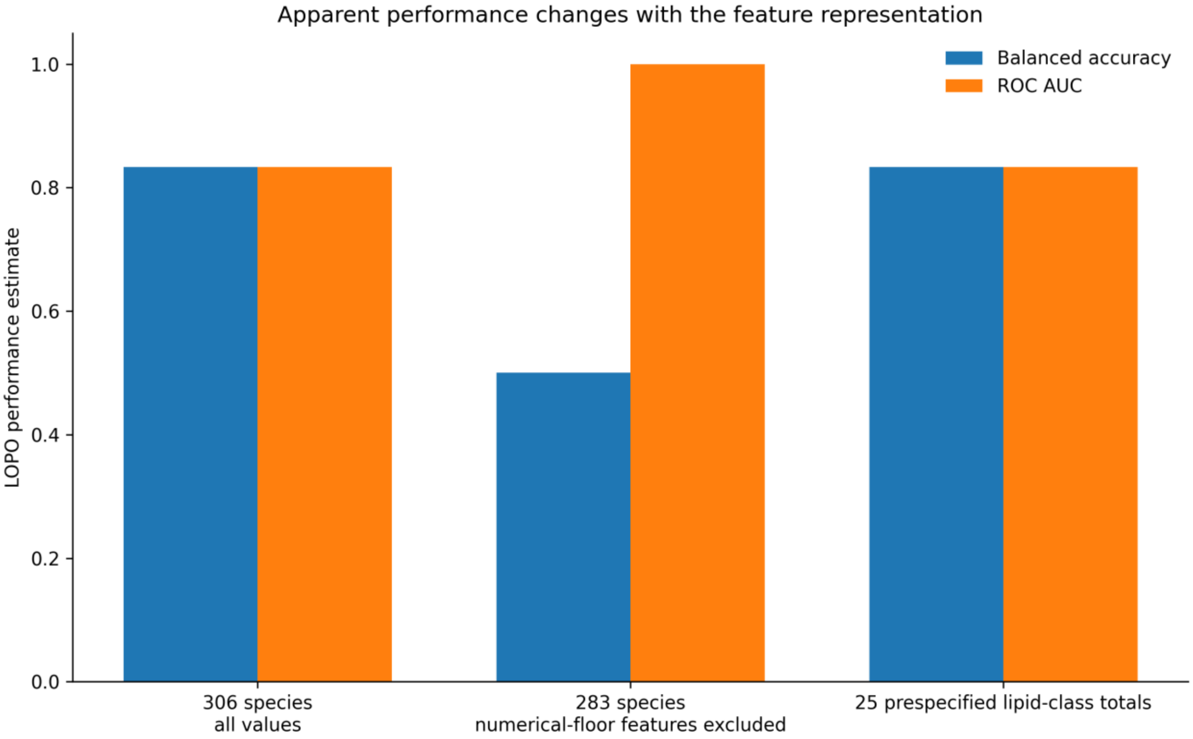


**Supplementary Figure S2. Sensitivity to feature representation**

Figure S2. LOPO balanced accuracy and receiver operating characteristic area under the curve (ROC AUC) at the prespecified $C = 0.1$ across three feature representations. Performance varied with feature representation in this five-patient cohort.

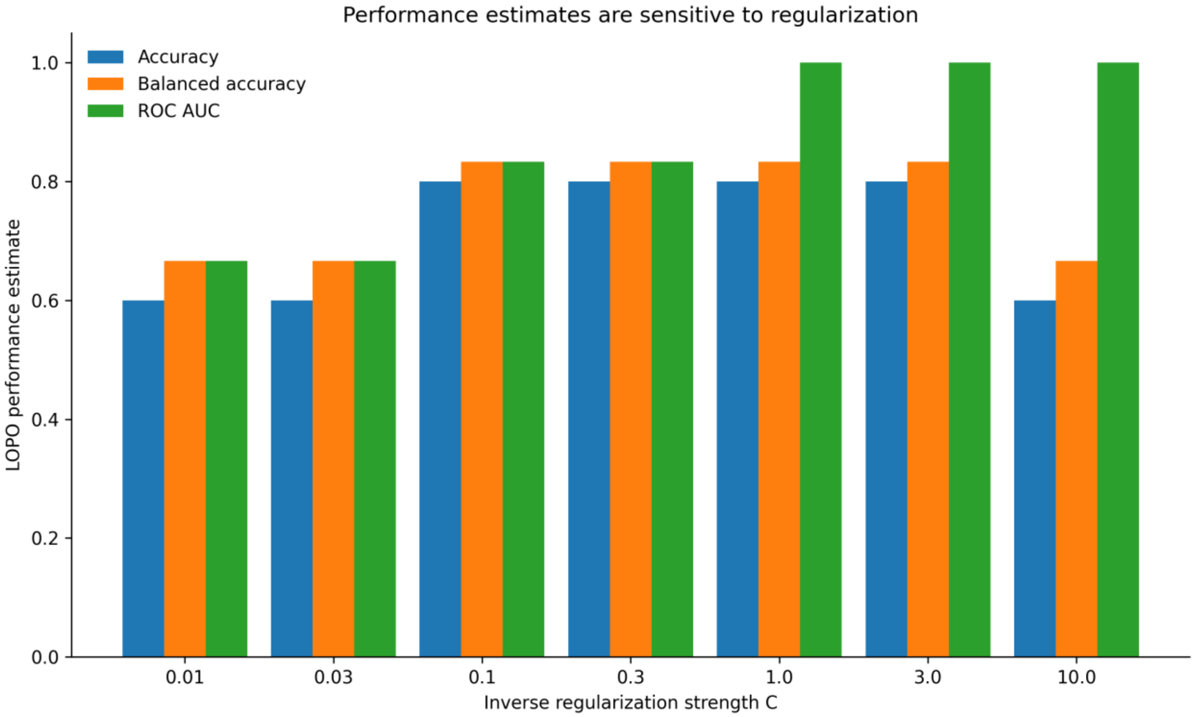


### Supplementary Figure S3. Sensitivity to regularisation

Figure S3. Accuracy, balanced accuracy and ROC AUC for the 25-class model across the prespecified regularisation grid. Performance varied across regularisation settings, limiting clinical interpretation of estimates from this five-patient cohort.

### Supplementary Table S3. Primary leave-one-patient-out predictions

| Study participant | Histology | Pathological sampled-node status | Probability positive | Predicted label | Agreement with pathology |
| --- | --- | --- | --- | --- | --- |
| P2 | SCC | Tumour-positive node | 0.537 | 1 | 1 |
| P5 | LUAD | Tumour-positive node | 0.503 | 1 | 1 |
| P6 | SCC | Tumour-positive node | 0.368 | 0 | 0 |
| P1 | SCC | Histologically tumour-negative sampled node | 0.459 | 0 | 1 |
| P4 | LUAD | Histologically tumour-negative sampled node | 0.314 | 0 | 1 |

SCC, squamous cell carcinoma; LUAD, lung adenocarcinoma. Pathology and predicted labels refer to the sampled node: 1, tumour-positive; 0, tumour-negative. Agreement with pathology is coded 1 for agreement and 0 for disagreement. All five primary specimens contained tumour.

### Supplementary Table S4. Model and regularisation sensitivity

| Feature representation | C | Accuracy | Balanced accuracy | ROC AUC | Exact P accuracy | Exact P balanced | Exact P AUC |
| --- | --- | --- | --- | --- | --- | --- | --- |
| 306 species, all values | 0.1 | 0.800 | 0.833 | 0.833 | 0.30 | 0.20 | 0.40 |
| 283 species, numerical-floor features excluded | 0.1 | 0.400 | 0.500 | 1.000 | 0.80 | 0.70 | 0.30 |
| 25 prespecified lipid-class totals | 0.01 | 0.600 | 0.667 | 0.667 | 0.70 | 0.50 | 0.50 |
| 25 prespecified lipid-class totals | 0.03 | 0.600 | 0.667 | 0.667 | 0.70 | 0.50 | 0.50 |

| Feature representation | C | Accuracy | Balanced accuracy | ROC AUC | Exact P accuracy | Exact P balanced | Exact P AUC |
|---|---|---|---|---|---|---|---|
| 25 prespecified lipid-class totals | 0.1 | 0.800 | 0.833 | 0.833 | 0.30 | 0.30 | 0.40 |
| 25 prespecified lipid-class totals | 0.3 | 0.800 | 0.833 | 0.833 | 0.30 | 0.30 | 0.40 |
| 25 prespecified lipid-class totals | 1.0 | 0.800 | 0.833 | 1.000 | 0.30 | 0.20 | 0.40 |
| 25 prespecified lipid-class totals | 3.0 | 0.800 | 0.833 | 1.000 | 0.30 | 0.20 | 0.40 |
| 25 prespecified lipid-class totals | 10.0 | 0.600 | 0.667 | 1.000 | 0.50 | 0.50 | 0.40 |

### Supplementary Table S5. Exhaustive exact label-permutation results for the primary model

| Pattern P2/P5/P6/P1/P4 | Accuracy | Balanced accuracy | ROC AUC | Brier | Observed |
|---|---|---|---|---|---|
| 11100 | 0.800 | 0.833 | 0.833 | 0.234 | 1 |
| 11010 | 0.800 | 0.833 | 1.000 | 0.131 | 0 |
| 11001 | 0.000 | 0.000 | 0.000 | 0.581 | 0 |
| 10110 | 0.400 | 0.417 | 0.333 | 0.354 | 0 |
| 10101 | 0.600 | 0.667 | 0.333 | 0.390 | 0 |
| 10011 | 0.600 | 0.667 | 0.833 | 0.220 | 0 |
| 01110 | 0.200 | 0.167 | 0.000 | 0.474 | 0 |
| 01101 | 1.000 | 1.000 | 1.000 | 0.105 | 0 |
| 01011 | 0.400 | 0.333 | 0.167 | 0.320 | 0 |
| 00111 | 0.600 | 0.583 | 0.667 | 0.211 | 0 |

### Supplementary Table S6. Lipid-class coefficient direction and dispersion across leave-one-patient-out fits

| Lipid class | Mean coefficient | SD | Positive-sign folds | Negative-sign folds |
|---|---|---|---|---|
| THC | 0.09096 | 0.02196 | 5 | 0 |
| LPC(O) | 0.09056 | 0.01395 | 5 | 0 |
| LPC | 0.08900 | 0.01063 | 5 | 0 |
| Carnitine | 0.08164 | 0.00897 | 5 | 0 |
| CE | 0.07730 | 0.00853 | 5 | 0 |
| DHC | 0.07730 | 0.01194 | 5 | 0 |
| PC(P) | 0.06777 | 0.00897 | 5 | 0 |
| DG | -0.06650 | 0.02031 | 0 | 5 |
| PG | -0.06352 | 0.02335 | 0 | 5 |
| dhCer | 0.06275 | 0.01273 | 5 | 0 |
| Cer | 0.04866 | 0.03544 | 5 | 0 |
| PI | -0.04452 | 0.02866 | 0 | 5 |
| PC(O) | 0.03748 | 0.01990 | 5 | 0 |
| FFA | -0.03314 | 0.07382 | 1 | 4 |
| PC | -0.03165 | 0.03636 | 1 | 4 |
| OxPC | -0.02999 | 0.03948 | 0 | 5 |
| TG | -0.02922 | 0.05006 | 1 | 4 |

| Lipid class | Mean coefficient | SD | Positive-sign folds | Negative-sign folds |
| --- | --- | --- | --- | --- |
| PE | -0.02583 | 0.03532 | 1 | 4 |
| PE(P) | 0.02374 | 0.02634 | 4 | 1 |
| GM3 | -0.02370 | 0.04356 | 1 | 4 |
| PE(O) | 0.02334 | 0.02624 | 4 | 1 |
| MHC | -0.02070 | 0.03486 | 2 | 3 |
| PS | -0.01722 | 0.03697 | 1 | 4 |
| LPE | 0.01450 | 0.03333 | 3 | 2 |
| SM | 0.00047 | 0.03802 | 2 | 3 |

### Supplementary Table S7. Lipid species affected by the lower numerical bound

The final column counts patient–species pairs in which at least one of the two specimen measurements reached the numerical floor; it does not count individual specimen measurements.

| Lipid | Class | Affected patient–species pairs |
| --- | --- | --- |
| dhCer 18:0 | dhCer | 1 |
| MHC 20:0 | MHC | 1 |
| DHC 20:0 | DHC | 1 |
| THC 18:0 | THC | 1 |
| THC 20:0 | THC | 2 |
| THC 24:0 | THC | 1 |
| GM3 18:0 | GM3 | 1 |
| GM3 20:0 | GM3 | 3 |
| GM3 22:0 | GM3 | 2 |
| GM3 24:0 | GM3 | 1 |
| GM3 24:1 | GM3 | 1 |
| SM 31:1 | SM | 1 |
| SM 34:3 | SM | 2 |
| SM 36:3 | SM | 2 |
| PC 34:4 | PC | 1 |
| LPC 18:3 | LPC | 3 |
| LPC 20:0 | LPC | 1 |
| LPC 20:5 | LPC | 1 |
| LPC (O-20:0) | LPC(O) | 1 |
| LPC (O-22:1) | LPC(O) | 1 |
| LPC (O-24:0) | LPC(O) | 1 |
| C18-2 LinoleoylCarnitine | Carnitine | 2 |
| FFA 20:3 | FFA | 2 |

### Sensitivity of descriptive findings to the numerical floor

We excluded all 23 species with an abundance $\leq 0.000001$ in any of the ten specimens from the five NSCLC pairs, leaving 283 species. This matched the exclusion used in the species-level machine-learning sensitivity analysis. The retained abundances were unchanged, with no additional imputation or sample-level rescaling. We repeated concordance counts, paired tests and pathway-input selection. The node-positive group one-component PLS-DA was refitted after autoscaling the retained abundances without log transformation. Benjamini–Hochberg correction was recalculated across 283 tests within each group.

### Supplementary Table S8. Concordance and lipid selection after exclusion across all NSCLC specimens

| Measure | Positive, all | Positive, filtered | Negative, all | Negative, filtered |
| --- | --- | --- | --- | --- |
| Species analysed | 306 | 283 | 306 | 283 |
| Concordant shifts, n (%) | 35 (11.4) | 31 (11.0) | 236 (77.1) | 218 (77.0) |
| Concordantly higher in nodes | 29 | 26 | 138 | 129 |
| Concordantly higher in primary specimens | 6 | 5 | 98 | 89 |
| Pathway input species | 41 | 38 | 37 | 33 |
| Nominal paired-log volcano species | 1 | 1 | 37 | 33 |
| Species with BH $q < 0.05$ | 0 | 0 | 0 | 0 |
| Minimum BH q | 0.9385 | 0.9523 | 0.2709 | 0.2505 |

Concordance requires the same non-zero sign of $\log_2(\text{Node/Primary})$ in every patient within a group. Percentages use the number of species analysed in that column. Node-positive group pathway inputs were selected by first-component VIP $\geq 1.4$; node-negative group inputs required concordance, $|\text{mean paired } \log_2(\text{Node/Primary})| > 1$ and nominal paired $P < 0.05$. The nominal volcano criterion was $|\text{mean paired } \log_2(\text{Node/Primary})| > 1$ with $P < 0.05$. BH denotes Benjamini–Hochberg correction.

The four removed species concordant across node-positive pairs were dhCer 18:0, THC 24:0, LPC 20:5 and C18:2 acylcarnitine (labelled C18-2 LinoleoylCarnitine in the data). Refitting PLS-DA retained 38 of the original 41 pathway inputs (92.7%); only THC 20:0, LPC 20:5 and C18:2 acylcarnitine were removed, with no newly selected species. PC 35:0 remained the sole species in the node-positive group meeting both nominal paired-log volcano criteria.

The node-negative group pathway set retained 33 of 37 species (89.2%): 25 higher in nodes and eight higher in primary specimens. The removed species were GM3 18:0, GM3 24:1, LPC 20:5 and LPC(O-24:0). None of these four species reached the floor in the specimens from the node-negative group. Restricting exclusion to that group removed LPC 18:3 and FFA 20:3, retained 304 species and left all 37 pathway inputs selected. All 39 concordantly node-higher TG species, 13 DG species and 20 primary-higher CE species survived the global exclusion. Node-higher GM3 concordance decreased from six species to one because five GM3 species reached the floor in specimens from the node-positive group.

These analyses evaluate the stability of lipid selection. Target prediction and KEGG enrichment were not repeated, so unchanged pathway rankings or enrichment statistics cannot be inferred from input retention alone.

### Supplementary Table S9. Patient-specific pathway inputs and class totals

A. Patient-specific pathway inputs were species with $|\log_2(\text{Node/Primary})| > 1$. The NSCLC-wide exclusion removes the same 23 species from every NSCLC pair. The within-pair exclusion removes only species reaching the floor in either specimen of that patient. Patient 3 was evaluated separately as the non-malignant comparator.

| Patient | Species at floor in pair | Original pathway inputs | After NSCLC-wide filter | After within-pair filter |
| --- | --- | --- | --- | --- |
| P1 | 0 | 136 | 123 | 136 |
| P2 | 7 | 243 | 225 | 236 |
| P3 | 14 | 289 | n.a. | 275 |
| P4 | 2 | 184 | 166 | 182 |
| P5 | 19 | 109 | 93 | 96 |

| Patient | Species at floor in pair | Original pathway inputs | After NSCLC-wide filter | After within-pair filter |
| --- | --- | --- | --- | --- |
| P6 | 5 | 131 | 119 | 126 |

P3 had seven floor-affected species outside the 23-species NSCLC exclusion set; its sensitivity result therefore uses its own 14-species exclusion. A floor-affected species need not enter the original pathway set, for example when both specimens have the same floor value. n.a., not reported for the non-malignant comparator.

B. Class totals were recomputed from the retained species before calculating $\log_2(\text{Node/Primary})$. Entries give the number of classes with higher nodal abundance out of the 25 analytical classes.

| Patient | Node-higher classes, original | After NSCLC-wide filter | After within-pair filter |
| --- | --- | --- | --- |
| P1 | 18 | 18 | 18 |
| P2 | 25 | 24 | 25 |
| P3 | 25 | n.a. | 25 |
| P4 | 10 | 10 | 10 |
| P5 | 14 | 12 | 14 |
| P6 | 8 | 8 | 8 |

After NSCLC-wide exclusion, the P2 FFA class shifted slightly from $\log_2(\text{Node/Primary}) = 0.0508$ to $-0.0097$. In P5, the FFA shift changed from 0.0988 to $-0.0960$ and the GM3 shift from 1.8334 to $-0.1203$. Within-pair exclusion preserved the original class directions in both patients, although the P5 GM3 effect was smaller ($\log_2$ ratio 0.8231). All 25 classes remained higher in the P3 node after its within-pair exclusion. Thus, overall concordance was similar after exclusion, while selected species and a few class-level directions depended on the exclusion rule.

### Supplementary Table S10. Correlations between patient-level paired lipid-shift vectors

For each lipid and patient, the paired shift was $\log_2(\text{Node/Primary})$, calculated from protein-normalised abundances. Pearson $r$ describes linear association between two patients’ shift vectors; Spearman $\rho$ describes association between their ranks, using average ranks for ties. Values were calculated across all 306 species and after excluding the 23 species with an abundance $\leq 0.000001$ in any of the ten NSCLC specimens, leaving the same 283 species for every comparison. Patient 3 was excluded as the non-malignant comparator.

| Sampled node | Pair | 306 species, Pearson $r$ | 306 species, Spearman $\rho$ | 283 species, Pearson $r$ | 283 species, Spearman $\rho$ |
| --- | --- | --- | --- | --- | --- |
| Tumour-positive | P2–P5 | 0.189 | 0.297 | 0.534 | 0.343 |
| Tumour-positive | P2–P6 | 0.094 | −0.063 | −0.264 | −0.113 |
| Tumour-positive | P5–P6 | −0.222 | −0.295 | −0.428 | −0.310 |
| Tumour-negative | P1–P4 | 0.781 | 0.846 | 0.887 | 0.848 |

The lipid count is the dimension of each profile, not the biological sample size. The node-positive group contained three patients and the node-negative group two. Lipid species are interdependent, and the three comparisons within the node-positive group share patients. Coefficients are therefore descriptive; no inferential correlation P values or confidence intervals are reported. Correlation describes association of magnitudes or ranks and is distinct from directional concordance or agreement in absolute effect size.

The P1–P4 profiles were positively associated in this dataset, but one two-patient comparison cannot establish greater biological reproducibility in the node-negative group. Pearson estimates were sensitive to floor exclusion: the P2–P5 coefficient increased from 0.189 to 0.534 and P2–P6 changed from 0.094 to $-0.264$. Spearman coefficients changed less. These correlations describe profile similarity separately from the directional-concordance counts reported in Supplementary Table S8.

Paired t-tests used three or two biological pairs, corresponding to two or one degrees of freedom, respectively. Nominal P values, fold-change thresholds and directional counts were used to describe exploratory observations. None of the measured lipids met Benjamini–Hochberg $q < 0.05$. The greater 236/306 directional count across two patients cannot be directly compared with agreement across all three patients, and the 306 species do not represent 306 independent biological replicates.

### Supplementary Methods S1. Computational reproducibility

#### Input files and scope

Supplementary Analysis 1 contains two group CSV files, six patient Excel workbooks, three analysis scripts, a single execution script, software-version records, input checksums and reference numerical outputs. The input files contain the supplied protein-normalised lipid abundances. All five NSCLC primary specimens contained tumour. Patients 2, 5 and 6 form the node-positive group, and Patients 1 and 4 form the node-negative group. Patient 3 is used only for the separate descriptive comparator analysis. The biological unit is the patient; lipid species are not independent biological replicates. The archive identifiers P10, P11, P12, P13, P14 and P15 correspond to manuscript participants P1, P2, P3, P4, P5 and P6, respectively.

#### Execution and verification

Extract the complete NSCLC_Reproducibility_Package.zip archive and retain its directory structure. Use a Python 3.12 environment, preferably a separate virtual environment. Open a terminal in the extracted NSCLC_Reproducibility_Package folder and run:

```
python -m pip install -r requirements.txt
python run_all.py
```

The tested environment is Python 3.12.14, NumPy 2.3.5, pandas 2.2.3, SciPy 1.17.0, scikit-learn 1.8.0, matplotlib 3.10.8, Pillow 13.0.0 and openpyxl 3.1.5. On Windows, py -3.12 may be used in place of python. Do not use Python’s -O option, because the source-verification assertions are part of the workflow.

The runner verifies input checksums and writes new outputs to reproduced_results, leaving the inputs and bundled expected_results unchanged. It compares all 19 reference CSV/JSON files with the generated outputs, allowing relative tolerance $10^{-9}$ and absolute tolerance $10^{-12}$ for floating-point variation. A successful run reports “verification: passed”. The README provides individual-script commands, optional output-folder settings and a file-by-file mapping to manuscript results.

#### Machine learning and expected results

The primary model uses one row per NSCLC patient and 25 prespecified lipid-class $\log_2$(Node/Primary) ratios. Species abundances are summed within each tissue and class before calculating the ratio. Standardisation is fitted within each leave-one-patient-out training fold. Logistic regression uses L2 regularisation, $C = 0.1$, balanced class weights, the liblinear solver, max_iter = 10000, random_state = 0 and a classification threshold of 0.5. Sensitivity analyses use C = 0.01, 0.03, 0.1, 0.3, 1, 3 and 10 for the class and species representations.

All ten possible assignments of three positive and two negative labels are enumerated, including the observed assignment. Expected primary results are accuracy 0.800, balanced accuracy and ROC AUC 0.833, Brier score 0.2342, exact balanced-accuracy $P = 0.30$ and exact ROC AUC $P = 0.40$. The reference outputs reproduce the calculations; they do not provide independent biological or clinical validation.

#### Numerical-floor and correlation analyses

The global floor mask excludes a species if any of the ten NSCLC specimens has an abundance $\leq 0.000001$, retaining 283 of 306 species. The numerical-floor script also evaluates group-specific and patient-specific exclusions, paired $\log_2$ differences, paired tests and Benjamini–Hochberg adjustment. It reproduces 35 and 236 concordant species in the node-positive and node-negative groups before global exclusion, and 31 and 218 afterward. The first-component PLS-DA VIP calculation is refitted after exclusion; this is a check of the specified feature-selection calculation. The correlation script reproduces the four within-group Pearson and Spearman comparisons using all 306 species and the same 283-species retained set. Concordance and correlation remain descriptive.

### Locating the reported results

Paths below are relative to expected_results or, after execution, reproduced_results. Supplementary Tables S1 and S2 and the numerical values underlying Supplementary Figure S1 are available in floor_sensitivity/species_sensitivity.csv; the README specifies the corresponding row selections. Supplementary Tables S3–S7 map, respectively, to ml/tables/ML_patient_predictions.csv, ML_model_sensitivity.csv, ML_exact_label_permutations.csv, ML_lipid_class_coefficients_LOPO.csv and numerical_floor_affected_lipids.csv. All five files are in ml/tables.

Supplementary Table S8 uses floor_sensitivity/sensitivity_summary.json, species_sensitivity.csv and positive_pathway_input_sensitivity.csv. Supplementary Table S9 uses floor_sensitivity/patient_pathway_input_counts.csv and patient_class_total_sensitivity.csv. All files used for Tables S8 and S9 are in floor_sensitivity. Supplementary Table S10 uses correlations/within_group_shift_correlations.csv; the full vectors are in correlations/patient_log2_shift_vectors.csv. The Euclidean pseudo-F results are in ml/tables/ML_exact_multivariate_permutation.csv.

The workflow generates separate reproduction plots for Figure 4 and Supplementary Figures S2 and S3 in reproduced_results/ml/figures. The original manuscript and supplementary images are retained. The package does not regenerate every panel of Figures 1–3 or the image of Supplementary Figure S1.

### Scope of pathway reproducibility

This package starts from the supplied protein-normalised abundance tables. It does not reprocess raw LC–MS/MS data or rerun SwissTargetPrediction, STRING or KEGG enrichment. Complete reconstruction of the structure-based pathway analysis additionally requires the original lipid-to-HMDB/SMILES mapping, retained-target exports and selection rule, enrichment background, multiple-testing settings and database versions. The numerical-floor analysis evaluates lipid inputs to pathway prioritisation without recalculating pathway enrichment. These external-analysis records are not reconstructed from assumed default settings.

### Supplementary results and code availability

Supplementary Analysis 1 (NSCLC_Reproducibility_Package.zip) accompanies this document and contains the verified input files, analysis code and reference numerical outputs. Supplementary Methods S1 describes how to run the workflow and locate the outputs underlying the reported tables and figures. The original exploratory machine-learning script is also available at https://github.com/saeidghavami-crypto/NSCLC-METASTASIS-CLINICAL-PAPER. The consolidated package includes the numerical-floor and paired-shift correlation analyses as well as the machine-learning workflow.
